# Interpretable lead optimisation by deterministic bidirectional traversal of the space between known actives

**DOI:** 10.64898/2026.11.30.770266

**Authors:** Riddhi Sharma, Bhumika Choudhary, Shashwat Chandra, Shreyansh Seth, Shashank Gadamsetty, Suramya Asthana, Deepak Saini, Debarka Sengupta, Arjun Ray

## Abstract

The drug-like chemical space is vast, so lead optimisation works locally, in the neighbourhood of validated ligands and in the territory between them. A lead-optimisation idea is only as useful as it is traceable and obtainable, yet methods that connect two known actives to return structures with no derivation and no route to a purchasable compound are of no use. Here we present AURORA, a rule-based, seed-reproducible traversal that grows the core shared by two active ligands atom by atom, so that every intermediate is a connected, traceable substructure of one active. Each intermediate queries a two-stage index of about one billion purchasable compounds, returning analogues in about 4.4 s on one CPU thread, compared with an estimated 17 minutes for an exhaustive scan; for all 73,707 intermediates, this took about 90 hours instead of roughly 850 days. Across 162 GPCR and 486 PPAR*γ* agonist–antagonist pairs, AURORA generated 211 and 314 intermediates per pair, respectively, with no detectable shift in the predicted binding energy of known actives. DrugCentral queries recovered 25 and 24 known drugs; two fragments of a *δ*-opioid ligand in their source pair gave agonist-like and antagonist-like responses in a preliminary cell assay. AURORA is freely available as a web tool at https://aurora.raylab.iiitd.edu.in/.

## 1 Introduction

Lead optimisation advances by analogy. Medicinal chemists move from compounds of established activity towards variants with improved potency, selectivity and safety, and the pipeline this feeds is unforgiving: roughly 14% of drug candidates entering clinical trials reach approval [69]. The reasoning is local by necessity. Drug-like chemical space is estimated at more than 10^60^ molecules [7], and molecules of up to 17 heavy atoms alone number 166 billion [58], so the informative territory is the neighbourhood of validated ligands and, for two actives of one target, the territory between them. Analogy rests on the similarity principle, that structurally related molecules tend to share activity, but activity cliffs, in which small modifications cause large changes in potency, violate it [62]. Such territory therefore yields hypotheses, not predictions, and must be enumerated systematically and then assayed.

An enumeration is useful when it meets three conditions: the structures form a connected series, so that the structure–activity relationship can be read from one active to the other; each carries an explicit derivation, so that its proposal can be justified; and each leads to a compound that can be obtained, because a structure that can be neither bought nor made cannot be assayed. Current methods meet these conditions only in part. Matched molecular pair analysis catalogues the effects of single transformations that happen to occur in a data set [13, 26, 38]. Scaffold hopping and fragment linking, including recent generative linker models, start from one structure or from fragments, not from two complete actives [30, 36, 39, 40]. Molecular morphing, as implemented in Molpher, is the closest precedent, building paths between a source and a target through iterative atom- and bond-level operators [35]. None of these approaches returns, for two chosen actives, a connected set of intermediates that is both derived and linked to obtainable compounds.

Deep generative models set out to go beyond local edits by learning a distribution over molecules and sampling from it, with variational autoencoders [24, 45], adversarial networks [43] or reinforcement learning [47, 54] (reviewed in [16]; benchmarks [8, 52]). For the problem posed here, sampling has two drawbacks. A sampled molecule is only loosely tied to the actives that motivated it and its origin cannot be traced, which makes it hard to defend as a design decision [41]; and generated structures are often difficult to synthesise [20]. Synthesis-aware generators remedy the second drawback by assembling molecules from templates and purchasable building blocks [10, 22, 25], but they take a single molecule as input, not a pair of actives.

Cost and reliability add further limits. In the TargetDiff benchmark, 100 molecules for one pocket took about 2,500 s with Pocket2Mol, 3,400 s with the diffusion sampler and 7,800 s with an autoregressive baseline, or roughly 25–80 s per molecule [28, 51]. Optimisation-driven generators are constrained by the number of scoring-function calls more than by sampling, and under a budget of 10,000 calls most recent methods do not beat their predecessors [21], a limitation that is acute when scoring requires docking or quantum-chemical calculations [29]. Output quality is also uncertain. Across six structure-based generators, only 0–11% of molecules had valid three-dimensional conformations [3], and their poses showed more steric clashes, higher strain and fewer hydrogen bonds than experimental complexes [32]. Part of their docking advantage reflects molecular size, as Vina scores increase with molecular size [19]. Ligand-based generators can meet property objectives with molecules that chemists would reject [56, 66], and a generator trained on early-stage compounds recovered almost none of the later-stage compounds in in-house projects (0.00–0.04% of top-scored molecules, against 0.2–1.6% on public data) [31]. Lead optimisation thus calls less for novelty than for structures that stay close to validated chemistry and can be obtained.

Obtainability is increasingly a problem of retrieval. Make-on-demand and in-stock libraries contain billions of compounds [27, 61, 64], ultra-large docking campaigns on them have produced new chemotypes [48, 59], and synthetic accessibility can be estimated from fragment contributions [17]. At this scale the cost of search becomes the constraint. Morgan fingerprints [57] compared by the Tanimoto coefficient [4] are the standard, implemented in chemfp, FPSim2 and SmallWorld [9, 12**?**], yet scanning 5.5 billion compounds at one million fingerprints per second takes about 91 minutes per query. Optimised molecular similarity-search methods can substantially reduce the time required to search ultra-large chemical libraries. For example, SmallWorld uses precomputed molecular graph representations to accelerate the retrieval of structurally similar compounds from large databases [**?**]. Approximate indexing methods provide another route to efficient searching, with one approach reporting searches across more than one billion compounds in under a second on a single CPU core [44]. FAISS provides GPU-accelerated nearest-neighbour search for large-scale similarity retrieval [42]. In contrast, structure-based virtual screening via molecular docking is considerably more computationally demanding, motivating approaches that use machine-learning models to reduce the number of compounds that require docking [23]. Thus, large-scale molecular search is computationally tractable; however, fingerprint similarity does not necessarily imply similar biological activity, as structurally similar compounds can exhibit substantial differences in potency [62]. The usefulness of similarity-based retrieval therefore depends not only on search efficiency but also on the choice of query molecules.

Here we introduce AURORA, which supplies those queries by treating lead optimisation as a structural traversal between two active ligands. AURORA identifies the core shared by the pair, holds it fixed, and extends it atom by atom using only atoms and bonds of the endpoint being approached. Each intermediate is therefore a chemically valid, connected substructure of one active, and its derivation can be read from its structure. Running the traversal in both directions increases coverage: forward intermediates are substructures of the target and reverse intermediates are substructures of the source, so the two runs sample complementary parts of the space between the pair. The intermediates then query a two-stage similarity index, built by clustering followed by molecular-weight partitioning, of about one billion purchasable compounds, linking each traversal to obtainable material; the index is approximate, trading some recall for a per-query cost of seconds. By “deterministic” we mean rule-based, with no learned model: a seeded beam search ensures that a given pair and parameter set always return the same intermediates. Because every intermediate is a substructure of an endpoint, novelty arises at retrieval and not in the traversal, so AURORA is a parsimonious baseline that complements, and does not replace, unconstrained generators. AURORA supports lead optimisation by enumerating and sourcing the chemical space between two actives. It does not itself optimise potency, selectivity or ADMET. The same traversal can also nominate known drugs for repurposing, which we test as a proof of concept.

We evaluated AURORA on agonist–antagonist ligand pairs from two target families with ligands of differing function: 162 pairs for G protein-coupled receptors (GPCRs), the largest class of drug targets, with about a third of approved drugs acting on them [33, 60], and 486 pairs for the nuclear receptor PPAR*γ*, which regulates lipid and glucose metabolism and is the target of the thiazolidinedione antidiabetics [1]. AURORA produced, on average, 211 and 314 intermediates per pair, and each was matched to purchasable compounds in about 4.4 s on a single CPU thread. Against REINVENT 4, SYNTWINS and SYNFORMER, we compared predicted binding energies [65] and physicochemical properties with those of a control set of experimentally characterised actives, together with scaffold distribution and run time. Docking was used to identify plausible hits for follow-up and not to rank methods, and we draw no conclusion about relative performance from small differences in docking scores. Querying DrugCentral [2] with the intermediates recovered 25 and 24 compounds from the GPCR- and PPAR*γ*-derived sets, which shows overlap with known drug chemistry and not validation. As a proof of concept for repurposing [53], two recovered compounds that matched an intermediate exactly (Tanimoto 1.00) and have no reported δ-opioid receptor activity, gepefrine and guaiacol, were prioritised against the receptor structure [18] by docking and 1 *µ*s molecular dynamics, and then tested in a live-cell calcium-imaging assay. Gepefrine elicited a response in 96.9% of cells, comparable to the reference agonist SNC80 (98.6%), and the response was reduced by naloxone, whereas guaiacol abolished the SNC80-induced response, consistent with agonist-like and antagonist-like activity, respectively. This is a single-concentration, cell-based result for two compounds from the 49 DrugCentral recoveries (selection criteria in Methods 2.4.1), indicating that the pipeline can nominate testable candidates.

## 2 Materials and Methods

### 2.1 Deterministic Structural Traversal

AURORA is a bidirectional structural traversal framework comprising two complementary phases: (i) guided beam-search exploration to efficiently identify chemically plausible transformation trajectories and (ii) deterministic reconstruction to build additional intermediates by completing the target molecule from the conserved core. Rather than performing unconstrained molecular generation, the framework progressively transforms one molecule into another while preserving their common structural features. This strategy enables systematic exploration of the structural space connecting two compounds while maintaining structural similarity to both endpoints. The complete workflow comprises four sequential stages: (i) molecular standardisation, (ii) conserved core identification, (iii) guided molecular expansion, and (iv) deterministic reconstruction.

The framework was implemented in Python using RDKit [55] for molecular graph manipulation and descriptor calculation together with MolVS [63] for molecular standardisation. Throughout the pipeline, molecules were represented as canonical molecular graphs, allowing chemically valid transformations while preserving atomic connectivity.

AURORA is a rule-based structural traversal framework that guides molecular growth using predefined atoms and bonds from the input molecular pair. Each expansion adheres to the endpoint structures, ensuring that a given input pair, parameter configuration and random seed always return the same intermediates.

#### 2.1.1 Molecular Standardisation

Prior to structural comparison, both source and target molecules were standardised to ensure a consistent chemical representation independent of the original input format. Standardisation removes variations arising from protonation states, tautomeric forms, aromatic representations, and stereochemical assignments that could otherwise interfere with substructure matching or similarity calculations.

Molecular normalisation was performed using MolVS, followed by Kekulé transformation of aromatic systems to obtain a unique graph representation suitable for graph-based manipulation. All molecules were subsequently sanitised using RDKit to verify valency, aromaticity, and overall chemical consistency before downstream analysis. This preprocessing step ensured that structurally equivalent molecules were represented uniformly throughout the transformation process.

#### 2.1.2 Identification of the Conserved Molecular Core

The molecular transformation process is anchored to a conserved structural core that represents the largest chemically meaningful fragment shared between the source and target molecules. This conserved region remains invariant throughout the transformation and provides the structural scaffold upon which all subsequent molecular modifications are performed.

To maximise robustness across chemically diverse compounds, conserved cores were identified using a hierarchical strategy of increasing flexibility. Initially, predefined SMARTS patterns corresponding to commonly occurring aromatic scaffolds were searched in both molecules [68]. When a common SMARTS pattern was identified, the corresponding atom mapping was selected as the conserved core.

If no suitable SMARTS match was detected, Murcko scaffolds were extracted from the source molecule using RDKit’s scaffold generation utilities [5] and evaluated for their presence within the target molecule. Candidate scaffolds were accepted only when they contained at least five atoms and included one or more five- or six-membered rings, thereby excluding trivial fragments that provide limited structural context.

For molecule pairs lacking compatible Murcko scaffolds, the conserved region was determined using RDKit’s Maximum Common Substructure (MCS) algorithm [15]. A constrained MCS search was performed using strict atom and bond matching, valence preservation, ordered bond comparison, ring-closure enforcement, and complete-ring matching. These constraints ensured that the identified core represented a chemically meaningful shared scaffold while preventing unrealistic structural alignments.

Once identified, the conserved core defined the invariant region maintained throughout molecular growth. Simultaneously, an adjacency map describing all permissible atom-bond relationships in the target molecule was constructed. This adjacency information constrained subsequent molecular expansion, ensuring that every newly introduced bond corresponded to an existing connection within the target structure. To maximise structural diversity, the complete transformation procedure was executed in both source-to-target and target-to-source directions, generating complementary sets of intermediate molecules that were subsequently merged following duplicate removal. In the reverse run, the roles of source and target are exchanged: the adjacency map and the similarity objective are those of the source, so reverse-direction intermediates are substructures of the source.

#### 2.1.3 Guided Molecular Expansion

Starting from the conserved molecular scaffold, AURORA reconstructs the target molecule through iterative expansion. Rather than introducing new atoms or bonds, the framework traverses the structural space bounded by the source and target molecules, incrementally incorporating atoms adjacent to the currently reconstructed region while preserving the connectivity defined by the target. Every intermediate is therefore a chemically valid and fully traceable partial reconstruction of one endpoint molecule. Each new candidate undergoes chemical sanitisation before further expansion.

Because multiple chemically valid expansions may exist at each step, AURORA ranks candidates using a composite objective that favours progression towards the target while discouraging synthetically complex intermediates:

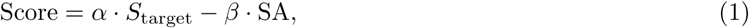

where *S*_target_ is the Tanimoto similarity of the candidate to the target molecule and SA is its synthetic accessibility score [17]. The coefficients *α* and *β* set the relative weight of structural similarity and synthetic tractability. During development, we also evaluated a third term, + *γ · S*_source_, which rewards similarity to the source molecule. This term was subsequently excluded because it did not improve intermediate quality, target convergence or overall recovery (Supplementary Fig. S1C–G). All reported results use Equation (1) with *α* = 1.5 and *β* = 4.0.

The scoring pin, which is at least one molecule reaching 95% target similarity, with molecule-level synthetic accessibility, calculated as the mean SA score of molecules that reached 95% target similarity, varied while the others were held fixed, and the values yielding the highest composite score were selected. The composite score combined pair-level convergence, defined as the proportion of pairs for which at least one molecule reached 95% target similarity, with molecule-level synthetic accessibility, calculated as the mean SA score of molecules reaching at least 70% target similarity. The contribution of the selected parameters was subsequently evaluated through an ablation analysis using a separate set of 858 molecular pairs, also constructed from randomly selected DrugCentral molecules. Seven configurations, comprising individual parameters, their combinations and a baseline without scoring terms, were compared based on target-similarity convergence, the proportion of molecules reaching 70% target similarity, synthetic accessibility and the number of molecules generated (Supplementary Fig. S1). Both datasets were separate from the main benchmark of 648 molecular pairs (162 GPCR and 486 PPAR*γ* pairs).

The first phase of AURORA uses a beam search that combines deterministic selection with limited stochastic sampling. At each expansion step, the framework scores all valid candidates, retains the highest-scoring ones deterministically, and fills the remaining beam positions by sampling from the top 500 near-optimal candidates with probability *ɛ* = 0.15. This hybrid strategy widens coverage of the bounded search space and reduces premature convergence on locally optimal solutions. All reported results use a beam width of 20, selected as described in Supplementary Fig. S1A,B.

Each accepted intermediate passes through duplicate removal and descriptor calculation before the next expansion cycle. We computed molecular weight, LogP, topological polar surface area (TPSA) and quantitative estimate of drug-likeness (QED) for every unique intermediate using RDKit. Expansion continues until one of three criteria is met: the candidate reaches 95% Tanimoto similarity to the target, no chemically valid extensions remain, or the search reaches a maximum depth of 100 steps.

#### 2.1.4 Deterministic Reconstruction

Beam search does not always reach the similarity threshold within the step limit. When it does not, AURORA runs a deterministic reconstruction phase. This phase returns to the conserved core and adds the remaining atoms of the target one at a time, following the connectivity of the target molecule, until the target is rebuilt. Each addition yields a new intermediate, which is recorded alongside the beam-search output. The phase involves no sampling, so it produces the same set of structures on every run for a given molecular pair. Reconstruction runs only when the beam search falls below the threshold; when the threshold is met, AURORA retains only the beam-search output.

This deterministic propagation preserves molecular connectivity throughout the reconstruction process and ensures that every bond introduced corresponds to a chemically valid connection present in the target molecule. Consequently, all atoms comprising the target structure are eventually incorporated while maintaining a single connected molecular graph.

#### 2.1.5 Structural Validation and Duplicate Removal

Chemical validity was enforced throughout both phases of molecular generation. Following every structural modification, the conserved molecular core was verified to ensure that neither atomic identities nor bonding patterns within the invariant scaffold had been altered during expansion. Candidate molecules violating these constraints were discarded immediately.

In addition to scaffold preservation, all generated structures were required to remain as single connected molecular graphs following RDKit sanitisation. Canonical isomeric SMILES representations were subsequently generated for every accepted intermediate and compared against a global deduplication set. This procedure eliminated redundant structures originating either within a single search direction or across the bidirectional transformation process, ensuring that the final output consisted exclusively of chemically unique intermediate molecules.

### 2.2 Comparative Benchmarking

To evaluate the performance of AURORA for intermediate structure generation, we compared its ability to generate chemically valid and structurally relevant molecules against three state-of-the-art molecular generation frameworks: REINVENT 4 [47], SYNTWINS [10], and SYNFORMER [22]. All methods were evaluated using identical source–target molecule pairs and subjected to a common post-processing pipeline comprising RDKit-based validity checking and canonical SMILES deduplication, thereby ensuring that differences in performance reflected the underlying generation strategies rather than downstream filtering.

REINVENT 4 was executed using its distributed `mol2mol_high_similarity.prior` model, which was first adapted to the benchmark datasets through transfer learning. Fine-tuning was performed for 100 epochs with a batch size of 32, using molecular pairs with Tanimoto similarity between 0.5 and 1.0, while maintaining `num_refs`=62. REINVENT was configured with a generation cap of 20,000 molecules per dataset; the counts in (fig. 9B) are post-filtering (molecules that share at least 50% Tanimoto similarity with the input molecules). All REINVENT experiments were performed on a single NVIDIA GPU (`cuda:0`) to utilise the framework’s native hardware acceleration.

SYNTWINS was evaluated using the default implementation of the `SynTree.get_twins()` workflow. Each molecule pair was processed independently, with cache reinitialisation before each run to eliminate carryover effects between successive generations. The framework employed the reaction templates and building-block libraries distributed with the original package and was executed entirely on CPU without any modification of default parameters.

SYNFORMER was evaluated using the official inference pipeline with the default encoder–decoder checkpoint (`sf_ed_default.ckpt`). Unless otherwise specified by the original implementation, all hyperparameters were retained at their default values. GPU acceleration was explicitly disabled by setting `CUDA_VISIBLE_DEVICES` to an empty string, and all computations were performed on the CPU to maintain consistency with the framework’s intended deployment.

Unlike learning-based approaches, AURORA does not require pre-training or model optimisation prior to molecular generation. Intermediate molecules are generated directly through the proposed bidirectional structural traversal algorithm using only the source and target compounds as input. Consequently, all AURORA experiments were performed entirely on CPU.

To ensure fair comparison across methods, runtime measurements were restricted to the molecular generation stage and excluded one-time overheads such as model loading, parameter initialisation, and dataset preprocessing. Since REINVENT 4 is the only GPU-accelerated framework included in the comparison, its runtime benefits from dedicated hardware acceleration, whereas AURORA, SYNTWINS, and SYNFORMER were executed exclusively on CPU. Therefore, any improvement in computational efficiency achieved by AURORA relative to REINVENT 4 represents a conservative estimate of its practical performance.

### 2.3 Molecular Organisation and Scalable Similarity Search

To enable efficient retrieval of structurally related compounds from large chemical repositories, we developed a hierarchical indexing framework that organises molecules by structural similarity and physicochemical properties. The indexing strategy was designed to support rapid identification of commercially available analogues for AURORA-generated intermediates while maintaining high retrieval accuracy across extremely large chemical libraries. The complete pipeline was applied to the ZINC-15 database, which comprises approximately 1 billion purchasable compounds [61]. RAll compounds in the database were retained for index construction without additional preprocessing. Rather than performing exhaustive pairwise similarity calculations, the framework progressively narrows the search space through hierarchical clustering followed by local similarity search, reducing computational complexity while enabling large-scale similarity retrieval.

#### 2.3.1 Molecular Representation

All molecules were represented using circular Morgan fingerprints generated with a radius of two and a fingerprint length of 2048 bits using RDKit’s `AllChem.GetMorganFingerprintAsBitVect` implementation [55]. Morgan fingerprints encode local atomic environments and molecular topology as fixed-length binary vectors, providing an efficient representation for large-scale similarity analysis while remaining compatible with Tanimoto-based similarity metrics. These fingerprint vectors served as the numerical representation for all subsequent clustering and retrieval operations.

#### 2.3.2 Hierarchical Database Organisation

Direct clustering of approximately one billion molecules is computationally infeasible due to the quadratic increase in pairwise comparisons as the database size grows. To address this limitation, the ZINC-15 database was first partitioned into equally sized subsets, from which representative molecules were sampled to estimate the global distribution of chemical space. This stratified sampling procedure ensured that structurally diverse molecular classes were proportionally represented during cluster initialisation while substantially reducing the computational cost associated with centroid estimation. We implemented clustering using FAISS (v1.7.2) [14]. Cluster centroids were initialised by randomly sampling training vectors and subsequently refined using Lloyd’s algorithm. Clustering was performed using Euclidean distance between 2048-bit Morgan fingerprint vectors. To select the number of clusters, we evaluated three elbow-detection strategies on the within-cluster sum of squared distances (Supplementary Fig. S2): the Kneedle method selected *k* = 3,000, second-derivative analysis selected *k* = 1,000, and a 5% percentage-drop threshold selected *k* = 500. We adopted *k* = 1,000 for all reported results, balancing cluster granularity against index build time and memory footprint at billion-compound scale.

To further improve search efficiency, each cluster was independently partitioned according to molecular weight. This within-cluster partitioning further restricted the candidate search space, allowing similarity calculations to be performed only among molecules belonging to the corresponding molecular weight partition.

#### 2.3.3 Similarity Retrieval

For every intermediate molecule generated by AURORA, a Morgan fingerprint was first computed using the same fingerprinting parameters employed during database construction. The fingerprint was subsequently assigned to its nearest cluster centroid, after which the corresponding molecular weight partition was identified. Candidate molecules within this partition were ranked by their Tanimoto similarity to the query molecule, enabling rapid identification of structurally related compounds while avoiding exhaustive comparisons across the entire database.

The hierarchical organisation substantially reduces computational complexity by combining global clustering with local similarity search. Instead of evaluating every molecule contained within the ZINC-15 repository, similarity calculations are performed only within a restricted structural neighbourhood, thereby enabling scalable retrieval from databases containing billions of compounds.

#### 2.3.4 Nearest-Neighbour Ranking

Candidate molecules retrieved from the selected molecular weight partition were ranked according to their Tanimoto similarity with the query fingerprint,

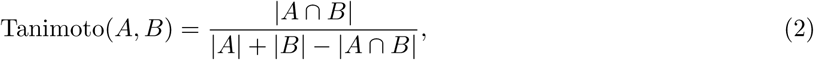

where *A* and *B* denote the binary Morgan fingerprints of the query and database molecules, respectively. The Tanimoto coefficient ranges between 0 and 1, with larger values indicating greater structural similarity.

For each generated intermediate, the highest-ranking neighbours were retained as candidate commercially available analogues. These retrieved molecules were subsequently used for downstream analyses, including physicochemical property comparison, docking studies, and experimental prioritisation.

### 2.4 Retrieval of Commercially Available Analogues

The hierarchical indexing framework enables rapid identification of commercially available compounds structurally related to the intermediates generated by AURORA. Rather than performing exhaustive similarity calculations against the complete ZINC-15 database, the retrieval strategy progressively restricts the search space by combining cluster-level localisation with local similarity ranking, thereby enabling efficient querying of a repository containing approximately one billion molecules.

For each intermediate molecule generated during molecule traversal, a 2048-bit Morgan fingerprint (radius = 2) was first computed using RDKit. The fingerprint was subsequently assigned to its nearest cluster centroid within the precomputed clustering index. Because each cluster represents a chemically coherent region of molecular space, this initial assignment substantially reduces the number of candidate molecules requiring explicit similarity evaluation.

Within the selected cluster, candidate molecules were further restricted according to molecular weight partitions generated during database organisation. Since structurally similar compounds generally exhibit comparable molecular weights, this additional filtering step further reduces computational complexity while preserving retrieval accuracy. Similarity calculations were therefore performed only among molecules within the corresponding molecular-weight partition, rather than across the entire cluster.

Candidate molecules were ranked by their Tanimoto similarity to the query intermediate using Morgan fingerprints. The highest-ranking compounds were retained as the nearest structural neighbors and considered commercially accessible analogs of the generated intermediate. Because all retrieved molecules originate from the ZINC-15 database, they are immediately available for downstream computational or experimental validation.

The hierarchical strategy lowers computational cost by replacing exhaustive searches with local neighbourhood exploration. Retrieval complexity therefore depends primarily on the selected cluster size rather than the complete repository. This approach enables scalable similarity searches across databases containing billions of molecules while maintaining high structural fidelity.

#### 2.4.1 Experimental validation of repurposing candidates

To investigate whether AURORA could identify molecules with potential for drug repurposing, all 20,061 GPCR-derived intermediates were searched against DrugCentral by Tanimoto similarity (Morgan, radius 2, 2,048 bits) at a threshold of 0.80, excluding matches to the source and target molecules, and every hit was traced back to its originating input pair (Supplementary Table 1). The identified compounds were then evaluated by molecular docking against the human *δ*-opioid receptor. From the 25 GPCR-derived hits, 23 had an exact match (Tanimoto 1.00) to an intermediate. These were docked to the δ-opioid receptor (PDB 4N6H) and filtered to exclude previously documented δ-opioid activity. Gepefrine and Guaiacol, the two compounds that passed all three criteria, were selected as repurposing candidates for further investigation as mentioned in Supplementary Table 1. Subsequently, both compounds underwent molecular dynamics simulations and experimental evaluation.

#### 2.4.2 In silico validation

The crystal structure of the human *δ*-opioid receptor (PDB ID: 4N6H) was obtained from the Protein Data Bank. Protein preparation was performed using AutoDock Tools [50], which included removal of crystallographic water molecules and other non-essential heteroatoms, addition of polar hydrogen atoms, and assignment of Kollman charges.

The three-dimensional structures of Gepefrine and Guaiacol were obtained from Pubchem[67] and converted into energetically favourable conformations prior to docking. Ligand geometries were prepared using Open Babel, and Gasteiger partial charges were assigned before conversion to the PDBQT format.

Molecular docking was performed using AutoDock Vina 1.1.2[65].The best-ranked binding pose based on the predicted binding free energy was selected for subsequent molecular dynamics simulations.

All-atom molecular dynamics simulations were performed using GROMACS 2024.1 [34]. The protein was parameterised using the CHARMM36-feb2026 force field [37], [49], while ligand topologies were generated using the CHARMM General Force Field (CGenFF) version 5.0 [11]. The docked complexes were solvated in a dodecahedral box containing the CHARMM-modified TIP3P water model, and counter ions were added to neutralise the system. Following energy minimisation with the steepest-descent algorithm, the systems were equilibrated for 100 ps each under the NVT and NPT ensembles, with positional restraints applied to the protein and ligand heavy atoms. Production simulations were subsequently performed for 1 *µ*s using a 2 fs integration time step at 298 K and 1 bar under periodic boundary conditions, employing the V-rescale thermostat and C-rescale barostat. Long-range electrostatic interactions were treated using the particle mesh Ewald (PME) method with a real-space cutoff of 1.2 nm, while van der Waals interactions were computed using a force-switch modifier with a cutoff of 1.2 nm. All covalent bonds involving hydrogen atoms were constrained using the LINCS algorithm. Trajectory analyses were subsequently performed to evaluate the structural stability of the protein–ligand complexes throughout the simulation.

#### 2.4.3 Experimental validation by live-cell calcium imaging

The agonist- and antagonist-like activities of Gepefrine and Guaiacol, respectively, were evaluated using live-cell calcium imaging in SH-SY5Y cells. Cells were loaded with Fluo-4 AM (1 *µ*M) and incubated for 20 min in calcium- and magnesium-free medium. Following two washes with 1*×* HBSS (calcium- and magnesium-free), fluorescence imaging was performed using an Olympus IX83 epifluorescence microscope and analysed using SlideBook Reader (Intelligent Imaging Innovations).

To assess agonist activity, cells were treated with Gepefrine (500 *µ*M), either alone or following 10-min pretreatment with naloxone (1 *µ*M). SNC80 (500 *µ*M) served as the reference agonist. To assess antagonist activity, cells were pretreated with Guaiacol (500 *µ*M) for 10 min, followed by stimulation with SNC80 (500 *µ*M). Naloxone (1 *µ*M, 10-min pretreatment) was included as a reference antagonist. Guaiacol alone (500 *µ*M) was also evaluated to assess its agonist activity, while DMSO served as the vehicle control. Each condition was evaluated in three independent replicates.

Images were acquired at 1 frame/s for 120 frames, comprising 10 baseline frames followed by ligand addition and 110 s of post-treatment recording. Individual cells were delineated as regions of interest (ROIs), and mean fluorescence intensity was extracted for each ROI at every frame. Calcium responses were expressed as Δ*F_t_/F*_0_ = (*F_t_ − F*_0_)*/F*_0_, where *F_t_* represents the fluorescence intensity at time *t* and *F*_0_ represents the mean fluorescence intensity over the 10 baseline frames. A cell was classified as responding if its peak fluorescence exceeded both 0.10 and five times the baseline standard deviation, and its signal subsequently returned below half of its peak amplitude within the recording period.

For statistical analysis, peak fluorescence responses were compared using one-way analysis of variance (ANOVA), followed by Tukey’s post-hoc test. Outliers were identified using Tukey fences (1.5*×* the interquartile range) within each dish and removed before statistical comparisons. Individual cells were treated as observations in the statistical analyses. Statistical significance was defined as *p <* 0.05.

## 3 Results

### 3.1 AURORA traverses the space between two known actives and links it to purchasable chemistry

AURORA takes two molecules active against the same protein, a source and a target, and returns the chemically valid structures that connect them, each with an explicit derivation from the pair (fig. 1A). It first identifies the structural core the two molecules share and holds it fixed. It then grows this core one atom at a time, adding only atoms and bonds that are present in the endpoint being approached. Candidates at each step are ranked by a composite score that rewards Tanimoto similarity to the target [4, 57] and penalises synthetic complexity [17]. Growth uses a beam search that explores many paths at once. When this search reaches the similarity threshold, its output is retained; when it stops short, a deterministic reconstruction phase completes the remaining atoms from the core so that the endpoint is reached.

**Figure 1:**
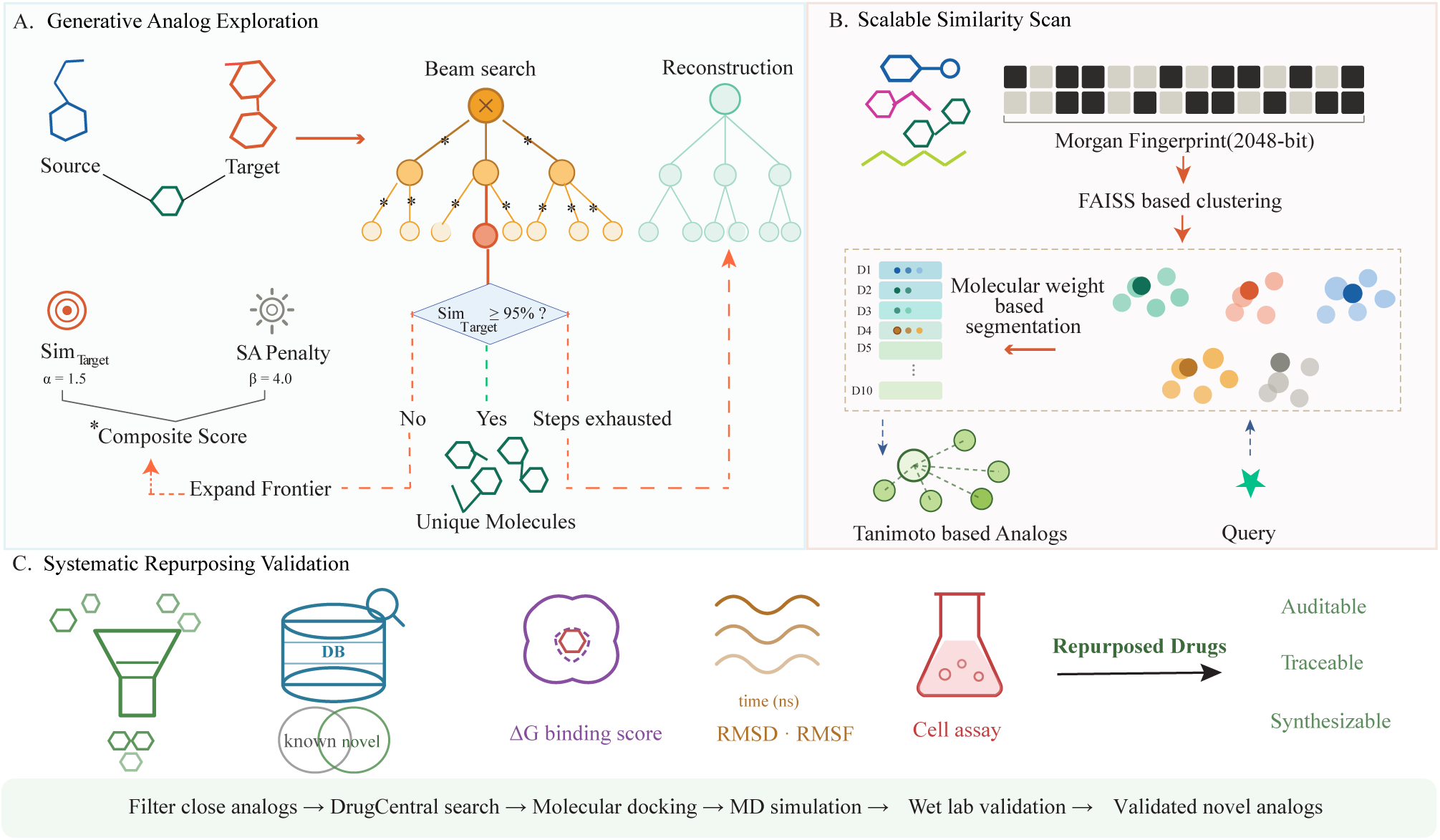
Generative Analog Exploration. The framework performs deterministic bidirectional structural traversal between two active endpoint molecules, links generated intermediates to large-scale purchasable chemical space using hierarchical similarity search, and prioritises candidates through downstream validation.

This construction is the central design principle. Because no atom or bond is introduced from outside the pair, every intermediate is a valid, connected substructure of one of the two actives, and its origin can be read directly from its structure. It also explains why AURORA is run in both directions. Each direction grows the shared core using only the atoms and bonds of the endpoint being approached, so intermediates from the source-to-target run are substructures of the target and those from the reverse run are substructures of the source; the two directions therefore sample different parts of the space between the pair (Section 3.2). For the same reason, novelty cannot arise within the traversal itself. AURORA therefore links each intermediate to purchasable chemistry (fig. 1B): 2,048-bit Morgan fingerprints of approximately one billion ZINC-15 compounds are organised by FAISS clustering [42] and molecular-weight partitioning, and each intermediate serves as a similarity query. Retrieved analogues are filtered by similarity and prioritised by docking and molecular dynamics (fig. 1C).

We evaluated each component in turn: the coverage and cost of the traversal (Sections 3.2 and 3.5), the pharmacological fidelity of its output (3.3), the scale and recall of retrieval (3.4.1), the recovery of known drugs (3.4.2) and the structural assessment of two repurposing candidates (3.4.3).

Together, AURORA provides an end-to-end framework that combines deterministic molecular traversal, scalable analogue retrieval and downstream pharmacological evaluation. The following sections assess the individual components of the framework and evaluate their contribution to molecular coverage, computational efficiency, pharmacological coherence and large-scale analogue discovery.

### 3.2 Bidirectional traversal yields hundreds of traceable intermediates per pair

To test whether AURORA can systematically explore the space between pharmacologically validated molecules, we applied it to 162 GPCR and 486 PPAR*γ* agonist–antagonist pairs (fig. 2A). Pairs were formed from every agonist–antagonist combination among ligands extracted from crystal structures in the Protein Data Bank [6]. The two target classes are well characterised pharmacologically and represent distinct target families, providing benchmarks to assess the consistency of AURORA across different molecular systems. For each pair, the traversal was run independently in the forward and reverse directions. The forward and reverse runs each contributed a substantial number of unique intermediates per pair (fig. 2B), and the merged set was larger than either run alone. In a representative pair, the two runs contributed different structures (fig. 2D). Merged and deduplicated within each pair, bidirectional traversal produced on average 211 unique intermediates per GPCR pair and 314 per PPAR*γ* pair (fig. 2C). Because every intermediate is a connected substructure of one endpoint, the forward and reverse runs explore the structural space from opposite directions, generating complementary sets of intermediate molecules along the route between the two endpoints(fig. 2D). Their synthetic accessibility (SA) scores were higher, that is, less accessible, than those of approved drugs (fig. 2E), and a representative pair shows the continuous sequence of valid intermediates between two endpoints (fig. 2F). Because pairs share ligands, many intermediates recur across pairs. Pooling and deduplication yielded 20,061 GPCR-derived and 53,646 PPAR*γ*-derived unique structures. These counts include all generated intermediates, irrespective of their Tanimoto similarity to the input molecules, as no similarity-based cutoff was applied. The resulting sets were used as queries in Section 3.4.

**Figure 2:**
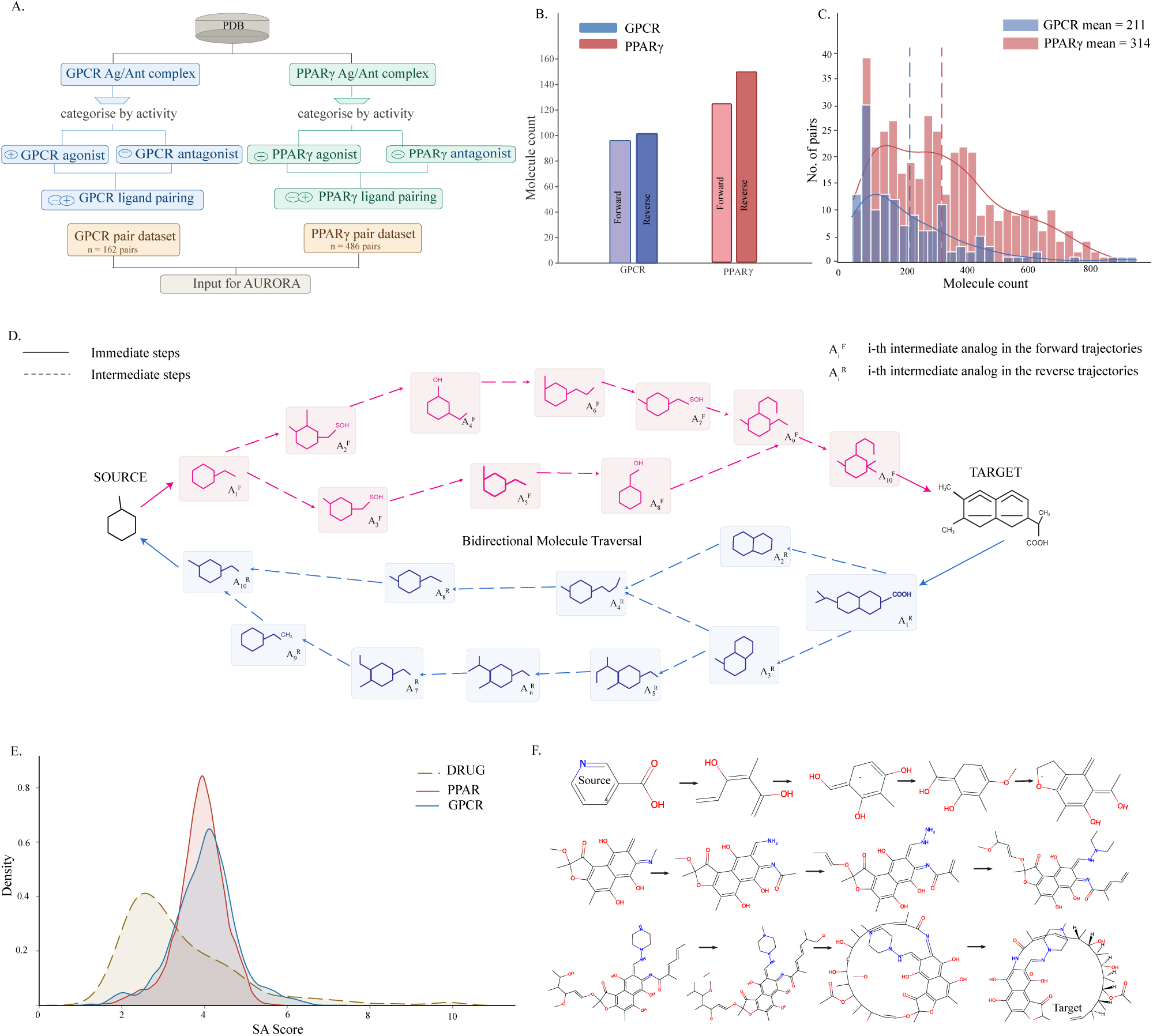
AURORA systematically traverses the structural space bounded by pharmacologically validated molecular pairs. (A) Construction of the GPCR and PPARγ benchmark datasets from agonist–antagonist ligand pairs. (B) Numbers of unique intermediates generated independently in the forward and reverse traversal directions. (C) Distribution of the total unique intermediates recovered per molecular pair following bidirectional traversal. (D) Representative forward and reverse transformation trajectories illustrating complementary structural reconstruction between the two endpoint molecules. (E) Synthetic accessibility (SA) score distributions of AURORA-generated intermediates compared with approved drugs from DrugCentral. (F) Representative sequence of chemically valid intermediate structures generated during structural traversal between a source and target molecule.

When beam search stopped short of the similarity threshold, deterministic reconstruction completed the path to the endpoint. Molecules recovered in this phase had significantly higher similarity to the target than those from beam search alone (P *<* 0.001; fig. 3A), as expected from its construction. The intermediates remained close to their source–target pairs in SA score (fig. 3B), thereby maintaining synthetic tractability throughout the transformation. Generation took 0.003 s per GPCR structure and 0.004 s per PPAR*γ* structure, counting every structure the search produced, including those later removed by deduplication (fig. 3C; comparison with other methods in Section 3.5).

**Figure 3:**
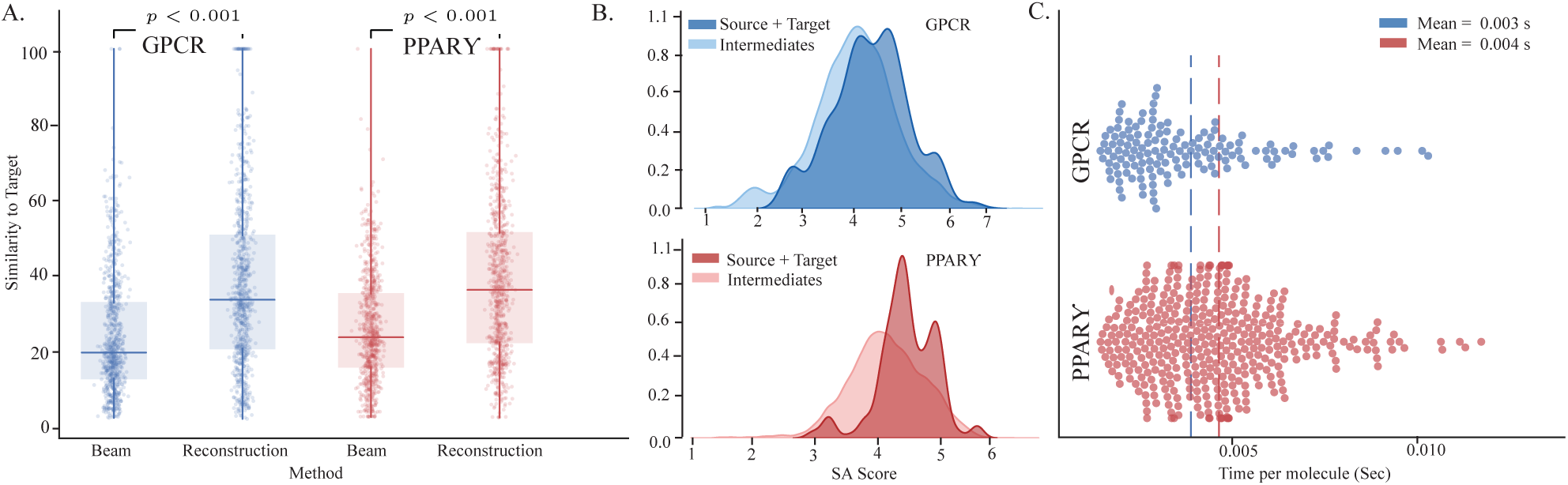
Deterministic reconstruction raises similarity to the target by construction without compromising synthetic feasibility or computational efficiency. **(A)** Reconstruction significantly increases the similarity of generated intermediates to the target molecule compared with conventional beam search across both GPCR and PPAR*γ* datasets (*p <* 0.001). **(B)** The reconstructed intermediates retain synthetic accessibility (SA) scores closely matching those of the source–target molecules, indicating preservation of chemical synthesizability. **(C)** Molecule generation remains computationally efficient, with reconstruction and generation times of 0.003–0.004 s across both datasets.

We selected the search parameters by sensitivity analysis (Methods 2.1.3; Supplementary Fig. S1). Convergence to the 95% similarity threshold showed a statistically significant but marginal variation across beam widths (*p <* 0.001), with absolute differences of less than 1 percentage point. We therefore selected a beam width of 20, which achieved comparable convergence while generating fewer molecules than a beam width of 200 (56,000 versus 87,000). A scoring function weighting similarity to the target by *α* = 1.5 and synthetic accessibility by *β* = 4.0 gave the best balance between progression towards the target and synthetic accessibility. These parameters were used for all analyses.

### 3.3 AURORA intermediates stay close to known actives in predicted binding energy and physicochemical properties

A traversal is useful for lead optimisation only if the generated intermediates retain important properties of known active molecules. We therefore compared AURORA with REINVENT, SYNTWINS, and SYNFORMER using the same GPCR-PPAR*γ* pairs. The control set consisted of experimentally characterised active molecules retrieved from the RCSB Protein Data Bank (PDB), which also served as input molecules for AURORA’s molecule-generation process. The GPCR control set included 81 molecules across 12 receptors, while the PPAR*γ* control set included 58 molecules. Each molecule was docked against its corresponding receptor structure. The GPCR receptor structures were mu-opioid (5C1M), delta-opioid (6PT3), rhodopsin (2ZIY), beta1 (2Y02), alpha2A (6KUX), adenosine (3QAK), muscarinic (3UON), metabotropic (4XAQ), orexin (4S0V), 5-HT1A (7UM4), kappa (4DJH) and sphingosine (3V3W), while PPAR*γ* docking used PDB structure 8C0C. Docking was performed using AutoDock Vina version 1.1.2 [65]. The same receptor-specific docking grids, docking settings and 50% Tanimoto similarity threshold were applied to both control and generated molecules. For each method, we measured the difference in median docking score relative to the control set across three Tanimoto similarity ranges (0.5–0.7, 0.7–0.9 and 0.9–1.0; fig. 4A). We also compared four physicochemical properties (LogP, topological polar surface area, QED and SA score) with those of the control set using the overlap coefficient (OVL; fig. 4B). Docking scores provide an approximate measure of binding and were used here to compare shifts relative to the control, rather than to rank molecules.

**Figure 4:**
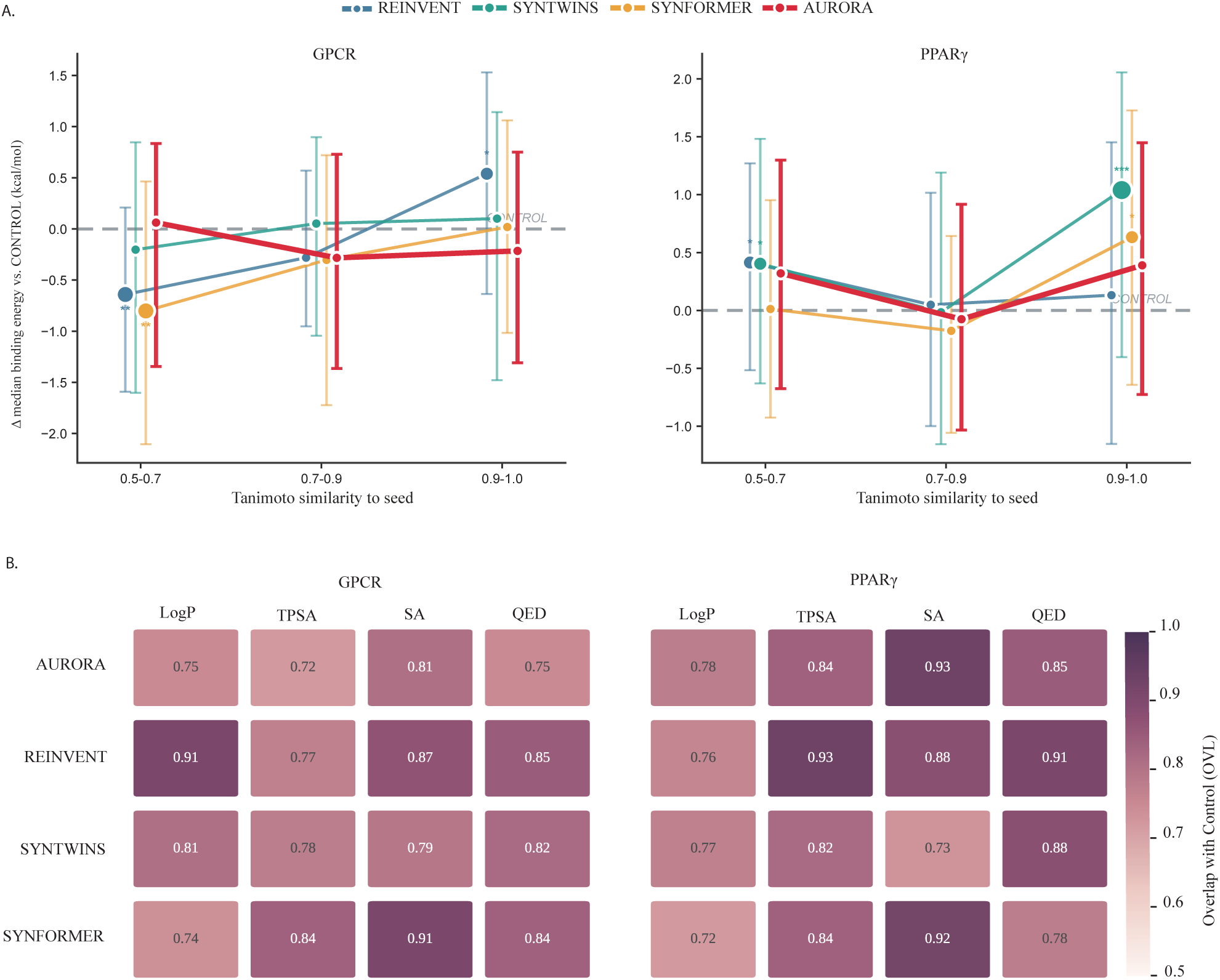
Predicted binding energies and physicochemical properties of generated molecules relative to control molecules. **A** Difference in AutoDock Vina binding energy between molecules generated by REINVENT, SYNTWINS, SYNFORMER and AURORA and the control set, in three bins of Tanimoto similarity to the seed molecule, for the GPCR (left) and PPAR*γ* (right) benchmarks. Points show the median difference and error bars the standard deviation across molecules; negative values indicate stronger predicted binding than the control. Asterisks denote differences from the control by Mann–Whitney U test (*^∗^P <* 0.05, *^∗∗^P <* 0.01, *^∗∗∗^P <* 0.001); no AURORA bin differed significantly. **B** Overlap coefficient (OVL) between the distributions of LogP, topological polar surface area (TPSA), synthetic accessibility (SA) score and QED of generated and control molecules for each method and benchmark. OVL = 1 indicates identical distributions.

AURORA’s median docking-score shift remained within 0.4 kcal mol*^−^*^1^ of the control in all six bins (GPCR: +0.06, *−*0.28 and *−*0.22 kcal mol*^−^*^1^; PPAR*γ*: +0.32, *−*0.08 and +0.38 kcal mol*^−^*^1^). None of these differences was statistically significant (fig. 4A). Statistical comparisons were performed using the Mann–Whitney U test, followed by correction for multiple comparisons. Each comparator showed a significant difference from the control in at least one target and in at least one similarity range. REINVENT and SYNFORMER showed docking scores that were 0.6–0.8 kcal mol*^−^*^1^ stronger than the control, with 0.5–0.7 similarity, on the GPCR set. REINVENT showed a 0.5 kcal mol*^−^*^1^ weaker score at 0.9–1.0 similarity. On the PPAR*γ* set, SYNTWINS and SYNFORMER showed scores that were 1.0 and 0.6 kcal mol*^−^*^1^ weaker, respectively, at 0.9–1.0 similarity. However, the differences between methods were not consistent across all comparisons. SYNTWINS on the GPCR set and REINVENT on the PPAR*γ* set, with high similarity, showed docking scores close to the control. In addition, the standard deviation within each bin was about 1 kcal mol*^−^*^1^, which was larger than the observed shifts.

The agreement in physicochemical properties also differed between the two targets (fig. 4B). For the PPAR*γ* dataset, AURORA showed the highest overlap with the control for LogP (OVL = 0.78) and SA score (0.93), while its overlaps for TPSA and QED were 0.84 and 0.85, respectively. REINVENT showed higher overlap for TPSA (0.93) and QED (0.91). In the GPCR dataset, AURORA showed overlap values of 0.75, 0.72, 0.81 and 0.75 for LogP, TPSA, SA score and QED, respectively. REINVENT showed the highest overlap for LogP (0.91), while other methods showed higher overlap for the remaining properties. Averaged across the four properties, AURORA achieved an overlap of 0.76 for the GPCR dataset and 0.85 for the PPAR*γ* dataset. The corresponding averages for the other methods ranged from 0.80 to 0.85 for GPCR and 0.80 to 0.87 for PPAR*γ*. Overall, AURORA showed greater physicochemical property agreement with the control on the PPAR*γ* dataset than on the GPCR dataset, although no single method consistently showed the highest overlap across all four properties and both target classes.

### 3.4 Hierarchical search links intermediates to purchasable analogues and recovers known drugs

#### 3.4.1 A two-stage index retrieves close purchasable analogues from one billion compounds in seconds per query

A traversal returns structures, not material, so each intermediate must be matched to compounds that can be obtained. Exhaustive fingerprint search at this scale costs minutes per query (Introduction), and a campaign needs one query per intermediate. We therefore built a two-stage index over about one billion ZINC-15 compounds [61] (fig. 1B). FAISS clustering [42] of 2,048-bit Morgan fingerprints into *k* = 1,000 groups (Methods 2.3.2; Supplementary Fig. S2) assigns each query to its nearest cluster, and exact Tanimoto ranking then runs within one molecular-weight partition of that cluster.

To evaluate retrieval performance, we used the ChEMBL compound collection ( 2.4 million compounds). We randomly selected 1,000 molecules as anchors and generated structurally modified variants using RDKit through methyl addition, methyl removal, and oxygen-to-nitrogen substitution. For each anchor, 70% of the generated variants were added back to the ChEMBL collection, while the remaining 30% were kept aside as held-out queries. These held-out molecules were used to test whether the index could retrieve their corresponding original anchors and added variants. Retrieval was performed by assigning each query to its nearest cluster, filtering compounds within a molecular weight range of ±50 Da, and ranking the remaining candidates by Tanimoto similarity, retaining hits with a similarity of at least 0.6. Recovery was evaluated across Tanimoto similarity bins based on the similarity between each held-out molecule and its original anchor. Recovery increased with similarity, reaching 0.51, 0.71, 0.84 and 0.96 in the 0.6–0.7, 0.7–0.8, 0.8–0.9 and 0.9–1.0 bins, respectively (fig. 5B). Recovery below 0.6 was low, although these bins contained relatively few molecules. Overall, these results indicate that the index retrieves close structural analogues more reliably than more distant molecules.

**Figure 5:**
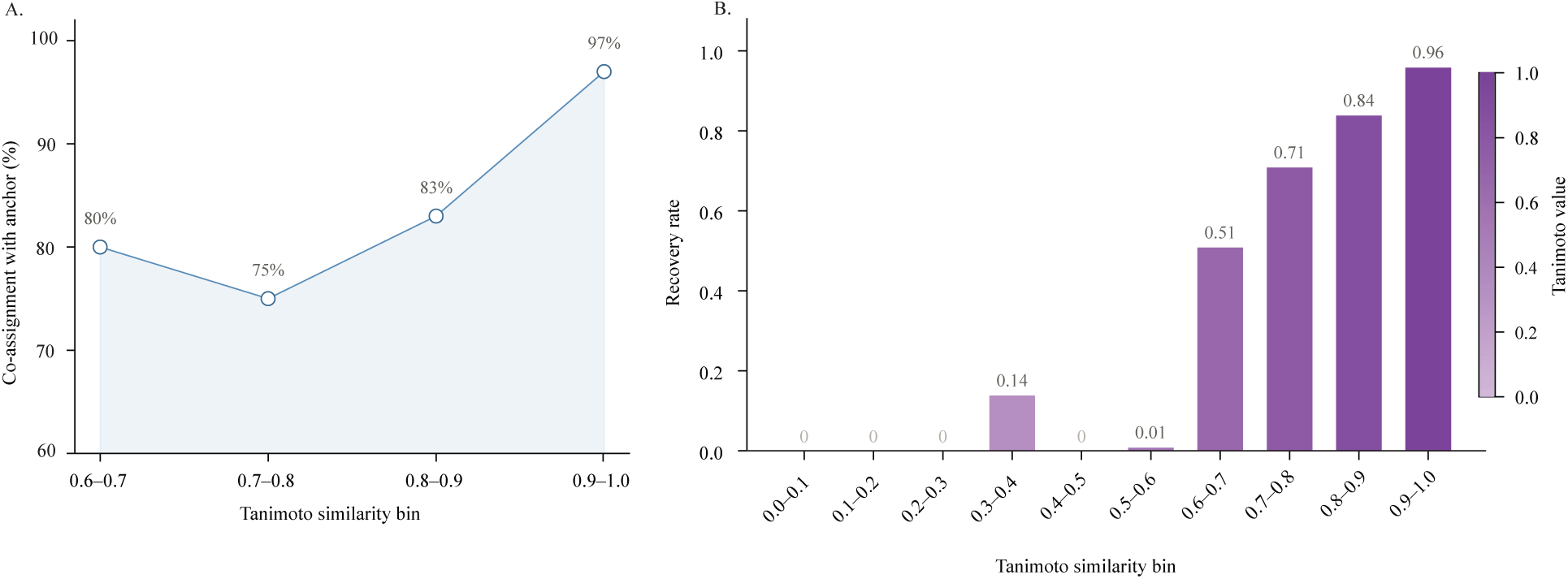
The two-stage index returns close analogues with high but similarity-dependent recovery. (A) Percentage of exhaustive-search neighbours that fall in the same cluster as their query molecule (“co-assignment with anchor”), in four bins of Tanimoto similarity from 0.6 to 1.0. (B) Recovery, defined as the fraction of exhaustive-search neighbours returned by the index, in bins of Tanimoto similarity from 0.0 to 1.0. Recovery was 0.51, 0.71, 0.84 and 0.96 in the four bins from 0.6 to 1.0, and at most 0.14 below 0.6. Each query is compared with one cluster and one molecular-weight partition, so the index is an approximate near-neighbor search (Methods 2.3).

We queried all 20,061 GPCR-derived and 53,646 PPAR*γ*-derived unique intermediates (Section 3.2) against ZINC-15 using a Tanimoto similarity threshold of 0.70. This retrieved 5,782 unique compounds from the GPCR set and 11,494 from the PPAR*γ* set. The mean retrieval times were 4.37 and 4.53 s per query, respectively (fig. 6A).

**Figure 6:**
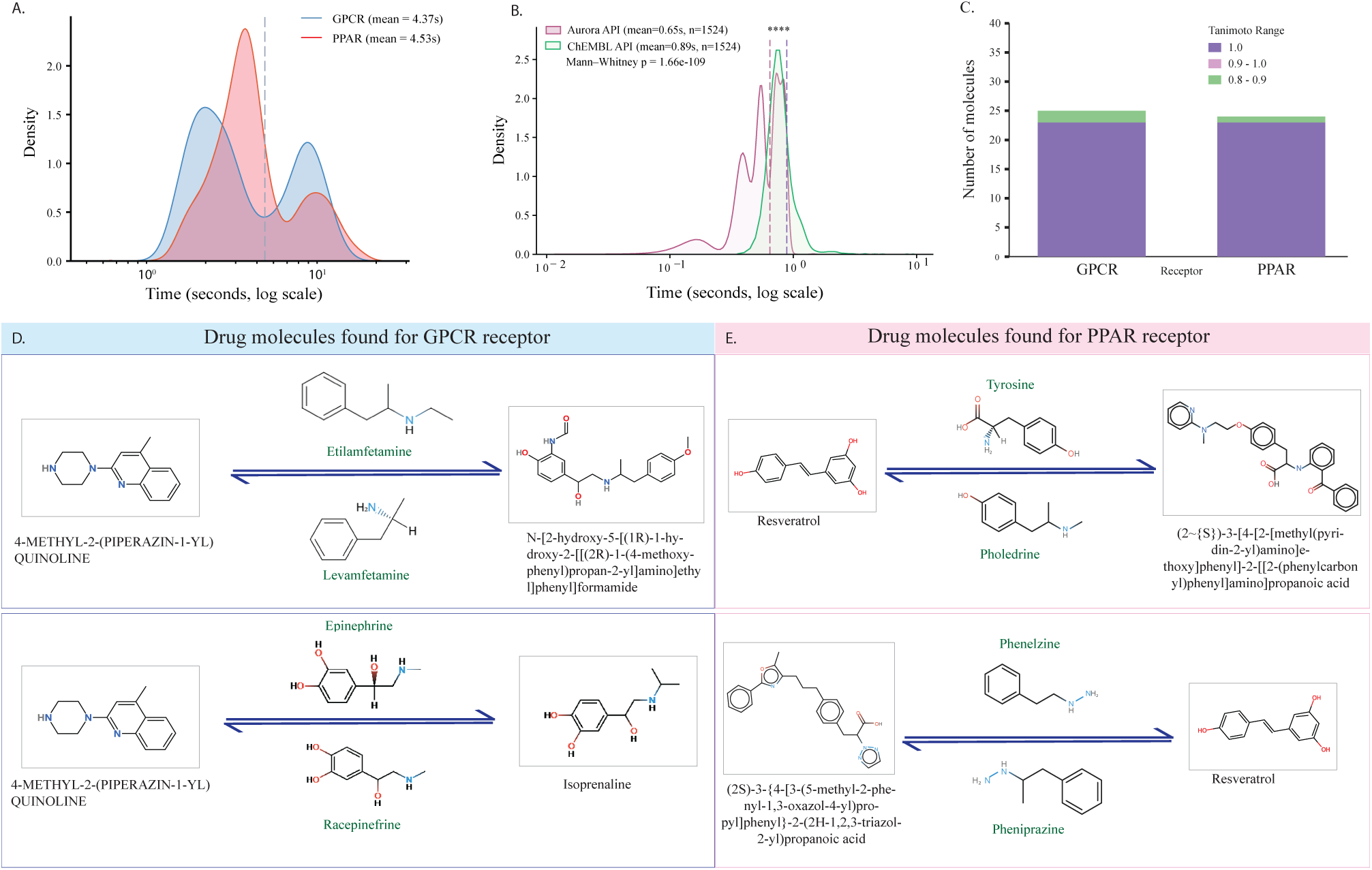
Retrieval time against ZINC-15 and ChEMBL, and recovery of DrugCentral compounds from AURORA intermediates. (A) Distribution of retrieval time per query molecule against ZINC-15 (approximately 10^9^ compounds) on a single CPU thread for the GPCR-derived (*n* = 20,061 queries) and PPAR*γ*-derived (*n* = 53,646 queries) intermediates. The time axis is shown on a logarithmic scale. Dashed lines indicate the mean retrieval times (4.37 s and 4.53 s, respectively). (B) Retrieval time per query for the local AURORA index and the public ChEMBL web API on a matched set of 1,524 queries (mean times of 0.65 s and 0.89 s, respectively; Mann–Whitney *P* = 1.66 *×* 10*^−^*^109^). This comparison combines a local index with a web service and is intended as a check of the implementation, not as a benchmark. (C) Number of DrugCentral compounds recovered from the GPCR- and PPAR*γ*-derived intermediates at a Tanimoto threshold of 0.80, after excluding matches to the source and target molecules. Compounds are coloured according to the Tanimoto similarity range of their best match. (D, E) Examples of recovered compounds (green names) from the GPCR-derived (D) and PPAR*γ*-derived (E) sets, respectively. Each example is shown alongside the source and target molecules of the pair from which the matching intermediate was derived.

In a separate analysis, we compared retrieval times between the AURORA API and the public ChEMBL API using an identical set of 1,524 query molecules and a Tanimoto similarity threshold of 0.80. The AURORA API completed retrieval in a mean of 0.65 s per query, compared with 0.89 s per query using the public ChEMBL API, which uses FPSim2 (version 0.7.4) (fig. 6B).

#### 3.4.2 Queries built from the intermediates recover known drugs that are not among the source or target molecules

To ask whether the traversed space overlaps with molecules of established pharmacological interest, we searched DrugCentral [2], which contains about 4,500 curated compounds across approved, investigational, withdrawn, and experimental categories, using the intermediates at a Tanimoto threshold of 0.80. After excluding compounds that matched a source or target molecule, the search recovered 25 distinct DrugCentral compounds from the GPCR-derived set and 24 from the PPAR*γ*-derived set (fig. 6C). Because the pooled intermediates served as queries, each hit is linked to the active pair that produced it, which a single-structure search of DrugCentral would not provide. Six compounds were recovered from both sets, and 19 and 18 were unique to the GPCR- and PPAR*γ*-derived sets, respectively. The GPCR-derived set recovered adrenergic and sympathomimetic amines such as epinephrine, racepinefrine, levamfetamine and etilamfetamine, and the PPAR*γ*-derived set recovered phenelzine, an antidepressant (fig. 6D,E).

The recovered compounds span diverse indications and regulatory categories, including withdrawn and experimental compounds (Supplementary Tables 2 and 3). Their recovery shows that the intermediates overlap chemistry that has been explored in drug discovery, and it is not evidence that they are candidates for therapy.

#### 3.4.3 Docking and molecular dynamics prioritise two recovered compounds for the *δ*-opioid receptor

As a repurposing test [53], we took the two compounds from the GPCR-derived DrugCentral recoveries that matched an intermediate exactly and had no reported *δ*-opioid activity, gepefrine and guaiacol (selection in Methods 2.4.1; provenance in Supplementary Table 1), and evaluated their interactions with the δ-opioid receptor. The human *δ*-opioid receptor was selected because it is one of the 12 receptors included in the GPCR benchmark and a high-resolution experimental structure is available [18]. Furthermore, the presence of phenolic groups in Gepefrine and Guaiacol provided a structural feature of interest for investigating their potential interactions with the receptor, given the role of tyrosine-like pharmacophores in opioid ligand recognition [46]. Neither compound has reported activity at the human *δ*-opioid receptor. Docking was performed against the orthosteric pocket (PDB 4N6H) using AutoDock Vina. The best-scoring poses for gepefrine and guaiacol had predicted binding energies of *−*6.5 and *−*6.8 kcal mol*^−^*^1^, respectively. These poses were selected as the starting structures for subsequent 1 *µ*s all-atom molecular dynamics simulations. Both ligands remained accommodated within the orthosteric pocket throughout the simulations (fig. 7A,B). The centre-of-mass distance between Gepefrine and the binding site remained relatively stable throughout the simulation, with a mean distance of 0.22 nm (fig. 7C). For Guaiacol, the corresponding mean distance was 0.67 nm (fig. 7D). Analysis of residue–ligand distances showed that Gepefrine maintained relatively short distances to Phe218 and Tyr308, with the Phe218 interaction remaining particularly stable (fig. 7E). Guaiacol showed distinct distance profiles with Ser131 and Ile277, with Phe277 remaining closer to the ligand throughout most of the simulation (fig. 7F).

**Figure 7:**
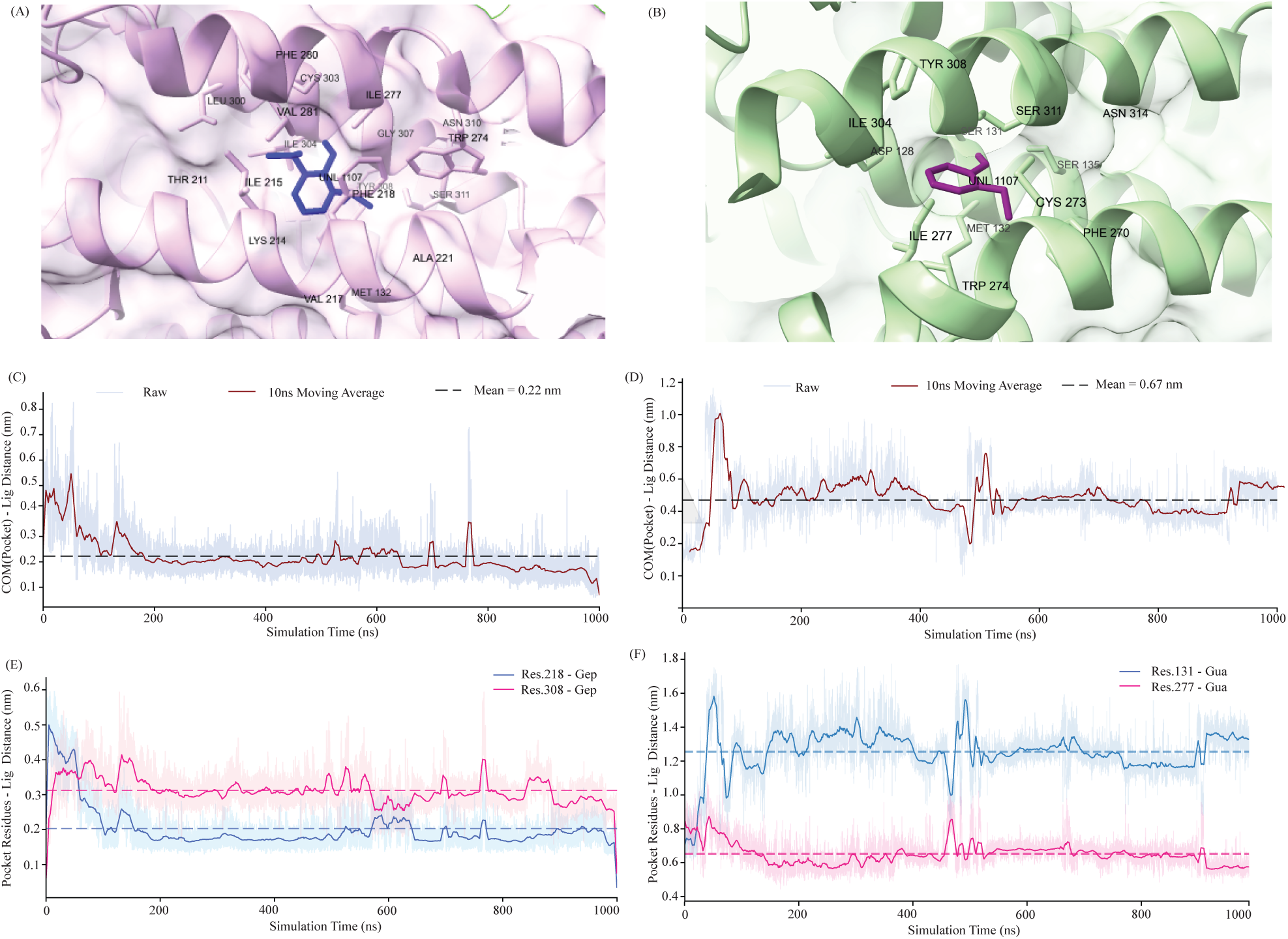
Structure-based validation of AURORA-prioritised repurposing candidates against the human *δ***-opioid receptor (PDB: 4N6H).** (A, B) Representative binding poses of Gepefrine (A) and Guaiacol (B) in the orthosteric binding pocket following 1 *µ*s of all-atom molecular dynamics simulations initiated from AutoDock Vina-docked poses. (C, D) Centre-of-mass (COM) distance between each ligand and the orthosteric binding pocket over the 1 *µ*s simulation for Gepefrine (C) and Guaiacol (D). Light lines represent the raw trajectories, solid lines show the 10 ns moving averages, and dashed lines indicate the mean COM distances (0.22 nm for Gepefrine and 0.67 nm for Guaiacol). (E, F) Distances between the ligands and selected receptor residues over time: Phe218 and Tyr308 for Gepefrine (E), and Ser131 and Ile277 for Guaiacol (F). Light traces represent the raw trajectories, solid lines indicate the 10 ns moving averages, and dashed lines denote the mean distances.

#### 3.4.4 Recovered compounds show agonist-like and antagonist-like activity in a cellular assay

Docking and molecular dynamics showed that gepefrine and guaiacol remain stably in the *δ*-opioid receptor orthosteric pocket (Section 3.4.3), but such simulations cannot separate binders from non-binders. Because neither compound has been reported to act at this receptor, we assessed their function directly in a live-cell calcium imaging assay, using the *δ*-opioid agonist SNC80 as the reference.

Representative fluorescence images of Fluo-4-loaded SH-SY5Y cells showed changes in intracellular calcium-associated fluorescence following ligand treatment (Fig. 8A). SNC80 and Gepefrine produced visibly stronger fluorescence signals, whereas these signals were markedly attenuated following pre-treatment with naloxone. Similarly, Guaiacol alone produced no evident increase in fluorescence, while Guaiacol pre-treatment suppressed the SNC80-induced fluorescence response.

**Figure 8:**
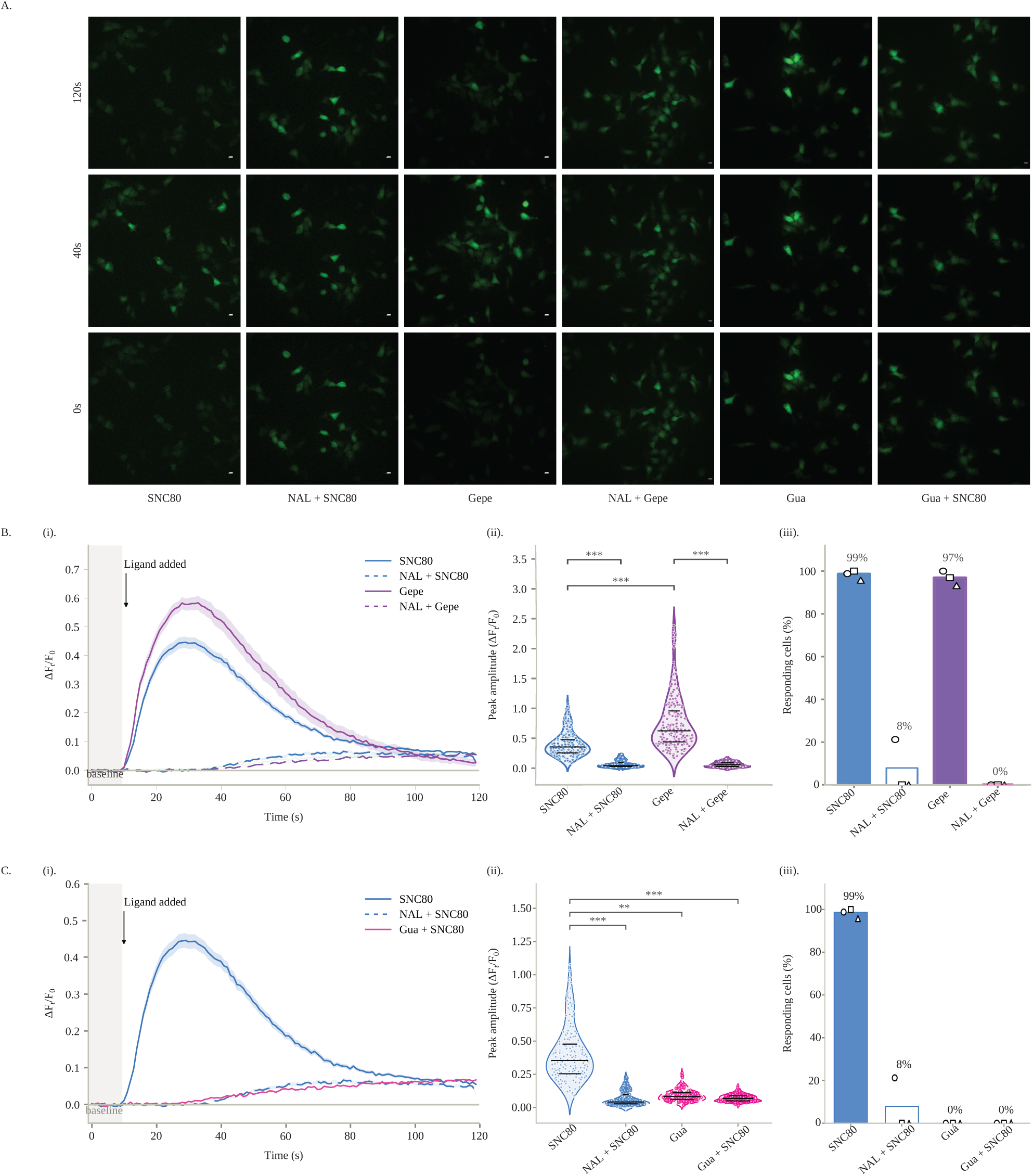
Experimental validation of Gepefrine and Guaiacol using live-cell calcium imaging in SH-SY5Y cells. (A) Representative fluorescence images of Fluo-4-loaded cells at 0, 40 and 120 s following treatment with the indicated conditions. (B) Agonist activity of Gepefrine. (i) Mean calcium responses (Δ*F_t_/F*_0_) over time following stimulation with SNC80 or Gepefrine (Gepe), with or without naloxone (NAL) pre-treatment. (ii) Distribution of peak calcium response amplitudes across individual cells, shown as violin plots. (iii) Percentage of responding cells for each condition. Gepefrine induced calcium responses comparable to SNC80, which were markedly reduced following NAL pre-treatment. (C) Antagonist activity of Guaiacol (Gua). (i) Mean calcium responses following stimulation with SNC80 alone or in the presence of NAL or Gua. (ii) Distribution of peak calcium response amplitudes across individual cells, shown as violin plots. (iii) Percentage of responding cells. Guaiacol pre-treatment abolished the transient calcium response to SNC80. SNC80 and NAL + SNC80 are shared reference controls in panels (B) and (C). Shaded regions in (B)(i) and (C)(i) represent the SEM, and arrows indicate ligand addition. Asterisks indicate statistical significance (\*\**p <* 0.01; \*\*\**p <* 0.001).

Quantification of the calcium responses further supported these observations (Fig. 8B,C). Gepefrine elicited a calcium response in 96.9% of cells, comparable to the response to the reference agonist SNC80 (98.6%) (Fig. 8B). Pre-treatment with naloxone markedly reduced the peak calcium response to Gepefrine and decreased the proportion of responding cells to 0%, indicating that Gepefrine-induced signalling was sensitive to opioid receptor antagonism. Guaiacol alone did not produce a substantial transient calcium response. Moreover, pre-treatment with Guaiacol markedly suppressed SNC80-induced calcium responses, abolishing detectable transient responses in all three independent replicates (0% responding cells; *p* = 0.003 versus SNC80 alone; Fig. 8C; Supplementary Fig. S3). Together, these findings support the agonist-like activity of Gepefrine and the antagonist-like activity of Guaiacol in the cellular assay.

### 3.5 AURORA concentrates its output on fewer scaffolds and generates retained molecules faster than the comparators

Generative tools differ in how they distribute their output across chemical space and in what they cost to run. We therefore compared AURORA with REINVENT, SYNTWINS and SYNFORMER, which represent reinforcement-learning, synthetic-route-guided and encoder–decoder generation, on the same GPCR and PPAR*γ* pairs (Methods 2.2), measuring scaffold distribution and generation time (fig. 9). All counts and times refer to molecules retained after the 50% Tanimoto similarity filter applied to every method.

**Figure 9:**
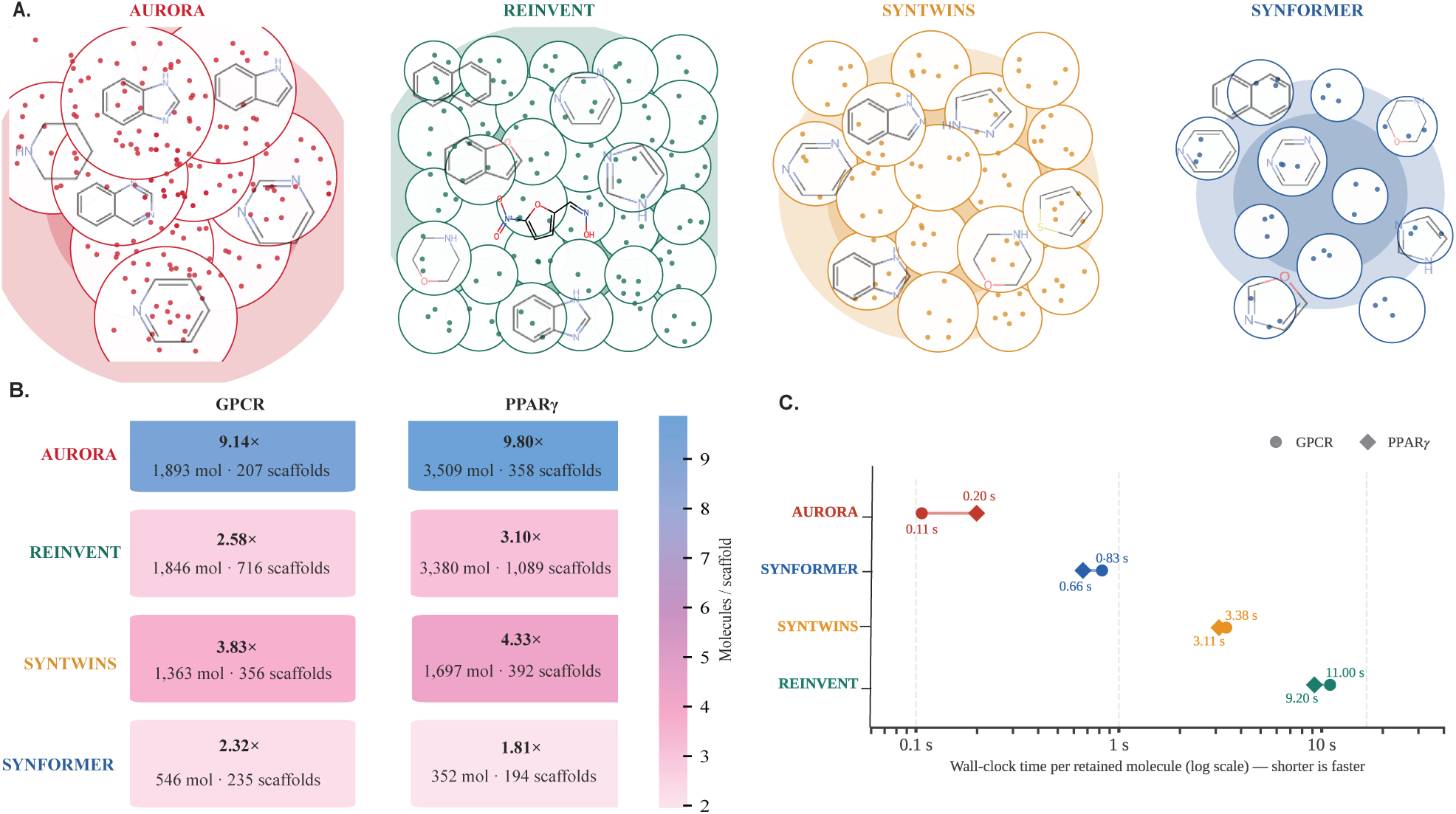
AURORA concentrates its output on fewer scaffolds and generates retained molecules faster than the comparators.**A.** Scaffold–molecule networks for the GPCR benchmark. Large circles represent unique Bemis–Murcko scaffolds, and small dots represent retained molecules; more circles indicate more scaffolds, and larger circles with denser dots indicate more molecules per scaffold. **B.** Molecules per scaffold for the GPCR and PPAR*γ* benchmarks, with the number of retained molecules and scaffolds in each cell. Counts are molecules retained after the 50% similarity filter (Methods 2.2). **C.** Mean wall-clock generation time per retained molecule (logarithmic scale) for both benchmarks. REINVENT ran on a GPU; AURORA, SYNTWINS and SYNFORMER ran on CPU.

AURORA’s retained molecules fell into fewer Bemis–Murcko scaffolds than those of the comparators (fig. 9A). On the GPCR set, AURORA produced 207 scaffolds, compared with 716 for REINVENT, 356 for SYNTWINS and 235 for SYNFORMER, and on the PPAR*γ* set 358 scaffolds, compared with 1,089, 392 and 194. AURORA nevertheless yielded more molecules per scaffold than any comparator: 9.14 on the GPCR set and 9.80 on the PPAR*γ* set, against 1.81–4.33 for the three alternatives (fig. 9B). Part of this is expected by construction, since every AURORA intermediate retains the shared core of its pair, and the molecules-per-scaffold ratio also depends on how many molecules each method retains, which ranged from 352 to 3,509. We therefore read this result as a description of how the output is distributed, with AURORA exploring fewer scaffold families more densely, and not as a measure of quality; unconstrained methods that give more scaffolds are better suited to broad searches for new chemotypes, whereas the task here is local exploration between two known actives.

Generation was faster for AURORA than for the comparators (fig. 9C). AURORA needed a mean of 0.11 s per retained molecule on the GPCR set and 0.20 s on the PPAR*γ* set, which was 3–103 times less than the comparators across both sets. The largest ratio was against REINVENT (103 and 46 times on the GPCR and PPAR*γ* sets), which ran on a GPU, and the smallest was against SYNFORMER (7.5 and 3.3 times). AURORA ran on CPU and needs no trained model beyond the two input SMILES strings. These times are per retained molecule, so they differ from the 0.003–0.004 s per generated structure in Section 3.2, which includes structures later removed by deduplication. In the same way, methods that generate many molecules that the 50% filter discards are penalised by this denominator. Together, AURORA generated retained intermediates in about a tenth of a second on CPU, with the output concentrated on fewer scaffolds than the comparators.

## 4 Discussion

AURORA supports lead optimisation by enumerating and sourcing chemical space between two actives for a given target; it does not itself optimise a property. From 162 GPCR and 486 PPAR*γ* agonist–antagonist pairs it produced on average 211 and 314 intermediates per pair (Fig. 2C). Each is a connected substructure of one endpoint, so the series can be read from one active to the other and each derivation is visible in the structure. Each intermediate was matched to purchasable ZINC-15 compounds in about 4.4 s per query on one CPU thread (Fig. 6A). The same traversal also serves repurposing: querying DrugCentral with the intermediates recovered 25 and 24 known drugs (Fig. 6C), and two of them without reported *δ*-opioid receptor activity, gepefrine and guaiacol, were prioritised by docking and 1 *µ*s molecular dynamics (Fig. 7) and gave responses consistent with agonist-like and antagonist-like activity in a calcium assay (Section 3.4.4; Fig. 8). Gepefrine elicited a response in 96.9% of cells against 98.6% for SNC80, with a higher mean peak amplitude, and naloxone reduced it (Fig. 8A); guaiacol abolished the SNC80 response (Fig. 8B).

Matched molecular pair analysis, scaffold hopping, generative models and synthesis-aware generators each address part of this problem, but none returns, for two chosen actives, a connected and derived set of intermediates linked to obtainable compounds. Molpher, the closest precedent, was not used as a benchmark here: its morphing operators are stochastic and can introduce atoms and bonds present in neither endpoint, so its output is not restricted to substructures of the pair and doesn’t give a connected set of intermediates that is both derived and linked to obtainable compounds. AURORA is a rule-based, seed-reproducible baseline that complements unconstrained generators and does not replace them. Because every intermediate is a substructure of an endpoint, novelty arises during the retrieval step rather than during traversal. The repurposing test illustrates this: gepefrine and guaiacol are known drugs, new only relative to the *δ*-opioid ligand space (Methods 2.4.1).

AURORA’s intermediates stayed close to known actives in predicted binding energy. Across all six similarity bins on both targets, median Vina scores shifted by at most 0.4 kcal mol*^−^*^1^ from the experimentally characterised controls, with no significant difference, whereas every comparator departed significantly from the controls in at least one bin (Section 3.3; Fig. 4A). Because the within-bin spread (about 1 kcal mol*^−^*^1^) exceeds these shifts, we do not rank methods on this basis. The stability across targets and similarity ranges is, however, what one would expect if restricting every step to atoms and bonds of known actives retains features that matter for binding, a hypothesis that pose and interaction analysis can test. The same construction concentrates the output on a small number of scaffold families (about nine molecules per scaffold, compared with two to four; Section 3.5, Fig. 9B), yielding dense local coverage of the space around a pair. The intermediates have higher SA scores, that is, are less synthetically accessible, than approved drugs (Fig. 2E), which is why each is linked to purchasable compounds. The hierarchical index retrieved close analogues in approximately 4.4 s per query using a single CPU thread. At this rate, processing all 73,707 intermediates would require approximately 90 h. In contrast, an exhaustive search across the full database for each query would require an estimated 850 days, highlighting the substantial reduction in computational time achieved through hierarchical indexing. This is a savings for a whole campaign, not a faster single search. Because the index is approximate (recovery 0.71 at our 0.70 threshold; Fig. 5B), the analogue lists are a lower bound. Querying DrugCentral recovered 25 and 24 known drugs from the GPCR- and PPAR*γ*-derived sets (Fig. 6C). The GPCR-derived set included adrenergic amines such as epinephrine and racepinefrine, recovered from pairs with the *β*-adrenergic ligand isoprenaline as an endpoint (Fig. 6D). Because most matches had a Tanimoto of 1.0, we interpreted this as overlap between the traversed space and established drug chemistry, not as validation.

The experiment shows that the pipeline can nominate testable candidates, not how often it does so. The two compounds were chosen from the recovered drugs by exact match to an intermediate, predicted docking affinity and the absence of reported *δ*-opioid activity (Methods 2.4.1). Both compounds matched an intermediate with a Tanimoto score of 1.0, indicating that structures along the traversal can coincide with known drugs not previously reported for the pair’s target. It does not test whether analogues at lower similarity keep that activity. The index scaling is shown separately for ZINC-15 (Section 3.4.1; Fig. 6A), so the two analyses support different claims. The assay used one concentration (500 *µ*M), three replicates and no dose–response; naloxone is not *δ*-selective; and simulations without a control ligand or replicates cannot discriminate binders from non-binders (Section 3.4.3; Fig. 7). The results are consistent with, and do not establish, receptor engagement. The benchmark covers two target classes, with 12 GPCRs and 81 ligands, dominated by the adenosine A2A receptor (56% of pairs) and *β*_1_ (19% of pairs), with heavily overlapping pairs, and AURORA needs two actives with a shared core. Prospective purchase and assay of analogues of selected intermediates, dose–response with a *δ*-selective antagonist, a Molpher comparison and size-matched docking controls are the natural next steps.

In summary, AURORA turns two known actives into a connected, traceable series of structures and links each to purchasable compounds. In two target families it produced hundreds of intermediates per pair, with median docking-score shifts of at most 0.4 kcal mol^-^¹ from the controls, none statistically significant. It retrieved purchasable analogues from a library of about one billion compounds in seconds per query on a single CPU thread and, through DrugCentral, nominated two known drugs that elicited agonist-like and antagonist-like responses at the *δ*-opioid receptor in cells. By making every proposal a substructure of a known ligand and every route to material explicit, AURORA gives lead-optimisation campaigns an auditable starting point, from which novelty can be sought at retrieval and tested by assay.

## Code Availability

The AURORA source code, comprising the structural traversal algorithm and the hierarchical similarity-search implementation, together with a command-line client (AURORA_CLI.py) for programmatic access, is available at https://github.com/Ray-Lab01/Aurora. A web interface is available at https://aurora.raylab.iiitd.edu.in/, which accepts two SMILES strings and returns the generated intermediates and their retrieved analogues.

## Acknowledgements/Funding

We acknowledge the financial support received from the Department of Science and Technology (DST), the All India Council for Technical Education (AICTE), and the Indraprastha Institute of Information Technology Delhi (IIIT-Delhi).

## Declaration of generative AI and AI-assisted technologies in the writing process

During the preparation of this work, the authors used Claude by Anthropic for manuscript review, proofreading, and formatting checks. After using this tool, the authors reviewed and edited the content as needed and take full responsibility for the publication’s content.

## References

[1] M. Ahmadian et al. PPAR*γ* signaling and metabolism: the good, the bad and the future. Nat. Med., 19 (5):557–566, 2013. doi: 10.1038/nm.3159.

[2] S. Avram, et al. DrugCentral 2023 extends human clinical data and integrates veterinary drugs. Nucleic Acids Res., 51(D1):D1276–D1287, 2023. doi: 10.1093/nar/gkac1085.

[3] B. Baillif, J. Cole, P. McCabe, and A. Bender. Benchmarking structure-based three-dimensional molecular generative models using GenBench3D: ligand conformation quality matters. *arXiv preprint arXiv:2407.04424*, 2024.

[4] D. Bajusz, A. Rácz, and K. Héberger. Why is Tanimoto index an appropriate choice for fingerprint-based similarity calculations? J. Cheminform., 7:20, 2015. doi: 10.1186/s13321-015-0069-3.

[5] Guy W. Bemis and Mark A. Murcko. The properties of known drugs. 1. molecular frameworks. Journal of Medicinal Chemistry, 39(15):2887–2893, 1996.

[6] Helen M Berman, John Westbrook, Zukang Feng, Gary Gilliland, Talapady N Bhat, Helge Weissig, Ilya N Shindyalov, and Philip E Bourne. The protein data bank. Nucleic acids research, 28(1):235–242, 2000.

[7] Regine S Bohacek, Colin McMartin, and Wayne C Guida. The art and practice of structure-based drug design: a molecular modeling perspective. Medicinal research reviews, 16(1):3–50, 1996.

[8] N. Brown, M. Fiscato, M. H. S. Segler, and A. C. Vaucher. GuacaMol: benchmarking models for de novo molecular design. J. Chem. Inf. Model., 59(3):1096–1108, 2019. doi: 10.1021/acs.jcim.8b00839.

[9] ChEMBL Group, EMBL-EBI. FPSim2: simple package for fast molecular similarity searches. https://github.com/chembl/FPSim2.

[10] Shuan Chen, Gunwook Nam, Aĺan Aspuru-Guzik, and Yousung Jung. Syntwins: a retrosynthesis-guided framework for synthesizable molecular analog generation. Chemical Science, 17(4):2255–2262, 2026.

[11] Anastasia Croitoru, Anmol Kumar, Jean-Christophe Lambry, Jihyeon Lee, Suliman Sharif, Wenbo Yu, Alexander D MacKerell Jr, and Alexey Aleksandrov. Increasing the accuracy and robustness of the charmm general force field with an expanded training set. Journal of chemical theory and computation, 21(6):3044, 2025.

[12] A. Dalke. The chemfp project. J. Cheminform., 11:76, 2019. doi: 10.1186/s13321-019-0398-8.

[13] A. Dalke, J. Hert, and C. Kramer. mmpdb: an open-source matched molecular pair platform for large multiproperty data sets. J. Chem. Inf. Model., 58(5):902–910, 2018. doi: 10.1021/acs.jcim.8b00173.

[14] Matthijs Douze, Alexandr Guzhva, Chengqi Deng, Jeff Johnson, Gergely Szilvasy, Pierre-Emmanuel Mazaŕe, Maria Lomeli, Lucas Hosseini, and Hervé Jégou. The faiss library. IEEE Transactions on Big Data, 2025.

[15] G. M. Downs and P. Willett. Maximum common subgraph isomorphism algorithms for the matching of chemical structures. Journal of Chemical Information and Computer Sciences, 34(5):1094–1107, 1994.

[16] Y. Du, A. R. Jamasb, J. Guo, T. Fu, C. Harris, Y. Wang, C. Duan, P. Lío, P. Schwaller, and T. L. Blundell. Machine learning-aided generative molecular design. *Nat*. Mach. Intell., 6:589–604, 2024. doi: 10.1038/s42256-024-00843-5.

[17] Peter Ertl and Ansgar Schuffenhauer. Estimation of synthetic accessibility score of drug-like molecules based on molecular complexity and fragment contributions. Journal of cheminformatics, 1(1):8, 2009.

[18] G. Fenalti et al. Molecular control of *δ*-opioid receptor signalling. Nature, 506(7487):191–196, 2014. doi: 10.1038/nature12944.

[19] B. Gao, H. Tan, Y. Huang, M. Ren, X. Huang, W.-Y. Ma, Y.-Q. Zhang, and Y. Lan. Reframing structure-based drug design model evaluation via metrics correlated to practical needs. Int. Conf. Learn. Represent. (ICLR), 2025.

[20] W. Gao and C. W. Coley. The synthesizability of molecules proposed by generative models. J. Chem. Inf. Model., 60(12):5714–5723, 2020. doi: 10.1021/acs.jcim.0c00174.

[21] W. Gao, T. Fu, J. Sun, and C. W. Coley. Sample efficiency matters: a benchmark for practical molecular optimization. Adv. Neural Inf. Process. Syst. (Datasets and Benchmarks Track), 35, 2022.

[22] Wenhao Gao, Shitong Luo, and Connor W Coley. Generative artificial intelligence for navigating synthesizable chemical space. arXiv preprint arXiv:2410.03494, 2024.

[23] F. Gentile et al. Artificial intelligence–enabled virtual screening of ultra-large chemical libraries with deep docking. Nat. Protoc., 17(3):672–697, 2022. doi: 10.1038/s41596-021-00659-2.

[24] Rafael Gómez-Bombarelli, Jennifer N Wei, David Duvenaud, Jośe Miguel Herńandez-Lobato, Benjamín Śanchez-Lengeling, Dennis Sheberla, Jorge Aguilera-Iparraguirre, Timothy D Wang, Li Bo, and Aĺan Aspuru-Guzik. Automatic chemical design using a data-driven continuous representation of molecules. ACS Central Science, 4(2):268–276, 2018.

[25] S. K. Gottipati, B. Sattarov, S. Niu, Y. Pathak, H. Wei, S. Liu, S. Blackburn, K. Thomas, C. Coley, J. Tang, S. Chandar, and Y. Bengio. Learning to navigate the synthetically accessible chemical space using reinforcement learning. Proc. 37th Int. Conf. Mach. Learn. (PMLR 119), 119:3668–3679, 2020.

[26] E. Griffen, A. G. Leach, G. R. Robb, and D. J. Warner. Matched molecular pairs as a medicinal chemistry tool. J. Med. Chem., 54(22):7739–7750, 2011. doi: 10.1021/jm200452d.

[27] O. O. Grygorenko, D. S. Radchenko, I. Dziuba, A. Chuprina, K. E. Gubina, and Y. S. Moroz. Generating multibillion chemical space of readily accessible screening compounds. iScience, 23(11):101681, 2020. doi: 10.1016/j.isci.2020.101681.

[28] J. Guan, W. W. Qian, X. Peng, Y. Su, J. Peng, and J. Ma. 3D equivariant diffusion for target-aware molecule generation and affinity prediction. Int. Conf. Learn. Represent. (ICLR), 2023.

[29] J. Guo and P. Schwaller. Augmented memory: sample-efficient generative molecular design with reinforcement learning. JACS Au, 4(6):2160–2172, 2024. doi: 10.1021/jacsau.4c00066.

[30] J. Guo, F. Knuth, C. Margreitter, J. P. Janet, K. Papadopoulos, O. Engkvist, and A. Patronov. Link-INVENT: generative linker design with reinforcement learning. Digital Discovery, 2(2):392–408, 2023. doi: 10.1039/D2DD00115B.

[31] K. Handa, M. C. Thomas, M. Kageyama, T. Iijima, and A. Bender. On the difficulty of validating molecular generative models realistically: a case study on public and proprietary data. J. Cheminform., 15:112, 2023.

[32] C. Harris, K. Didi, A. R. Jamasb, C. K. Joshi, S. V. Mathis, P. Lió, and T. Blundell. Benchmarking generated poses: how rational is structure-based drug design with generative models? arXiv preprint arXiv:2308.07413 (PoseCheck), 2023.

[33] A. S. Hauser, M. M. Attwood, M. Rask-Andersen, H. B. Schiöth, and D. E. Gloriam. Trends in GPCR drug discovery: new agents, targets and indications. Nat. Rev. Drug Discov., 16(12):829–842, 2017. doi: 10.1038/nrd.2017.178.

[34] Berk Hess, Erik Lindahl, David van der Spoel, Mark Abraham, Teemu Murtola, Artem Zhmurov, Szilárd Páll, Christian Blau, and GROMACS development team. Gromacs 2024.1 source code, February 2024.

[35] D. Hoksza, P. Škoda, M. Voršilák, and D. Svozil. Molpher: a software framework for systematic chemical space exploration. J. Cheminform., 6:7, 2014. doi: 10.1186/1758-2946-6-7.

[36] Y. Hu, D. Stumpfe, and J. Bajorath. Recent advances in scaffold hopping. J. Med. Chem., 60(4):1238–1246, 2017. doi: 10.1021/acs.jmedchem.6b01437.

[37] Jing Huang and Alexander D MacKerell Jr. Charmm36 all-atom additive protein force field: Validation based on comparison to nmr data. Journal of computational chemistry, 34(25):2135–2145, 2013.

[38] J. Hussain and C. Rea. Computationally efficient algorithm to identify matched molecular pairs (MMPs) in large data sets. J. Chem. Inf. Model., 50(3):339–348, 2010. doi: 10.1021/ci900450m.

[39] I. Igashov, H. Stärk, C. Vignac, A. Schneuing, V. G. Satorras, P. Frossard, M. Welling, M. Bronstein, and B. Correia. Equivariant 3D-conditional diffusion model for molecular linker design. *Nat*. Mach. Intell., 6: 417–427, 2024. doi: 10.1038/s42256-024-00815-9.

[40] F. Imrie, A. R. Bradley, M. van der Schaar, and C. M. Deane. Deep generative models for 3D linker design. J. Chem. Inf. Model., 60(4):1983–1995, 2020. doi: 10.1021/acs.jcim.9b01120.

[41] J. Jiménez-Luna, F. Grisoni, and G. Schneider. Drug discovery with explainable artificial intelligence. *Nat*. Mach. Intell., 2:573–584, 2020. doi: 10.1038/s42256-020-00236-4.

[42] Jeff Johnson, Matthijs Douze, and Hervé Jégou. Billion-scale similarity search with gpus. IEEE Transactions on Big Data, 7(3):535–547, 2019.

[43] Artur Kadurin, Alexander Aliper, Andrey Kazennov, Polina Mamoshina, Quentin Vanhaelen, Kuzma Khrabrov, and Alex Zhavoronkov. The cornucopia of meaningful leads: applying deep adversarial autoencoders for new molecule development in oncology. Oncotarget, 8(7):10883–10890, 2017.

[44] Kathryn E Kirchoff, James Wellnitz, Joshua E Hochuli, Travis Maxfield, Konstantin I Popov, Shawn Gomez, and Alexander Tropsha. Utilizing low-dimensional molecular embeddings for rapid chemical similarity search. In European Conference on Information Retrieval, pages 34–49. Springer, 2024.

[45] Matt J Kusner, Brooks Paige, and José Miguel Hernández-Lobato. Grammar variational autoencoder. In Doina Precup and Yee Whye Teh, editors, Proceedings of the 34th International Conference on Machine Learning, volume 70 of Proceedings of Machine Learning Research, pages 1945–1954. PMLR, 2017.

[46] Samo Lešnik, Éva Bertalan, Urban Bren, and Ana-Nicoleta Bondar. Opioid receptors and protonation-coupled binding of opioid drugs. International journal of molecular sciences, 22(24):13353, 2021.

[47] Hannes H Loeffler, Jiazhen He, Alessandro Tibo, Jon Paul Janet, Alexey Voronov, Lewis H Mervin, and Ola Engkvist. Reinvent 4: modern ai–driven generative molecule design. Journal of Cheminformatics, 16 (1):20, 2024.

[48] J. Lyu et al. Ultra-large library docking for discovering new chemotypes. Nature, 566(7743):224–229, 2019. doi: 10.1038/s41586-019-0917-9.

[49] MacKerell Laboratory. CHARMM36 additive force field: February 2026 update. https://github.com/Lemkul-Lab/toppar_c36_releases, 2026.

[50] Garrett M Morris, Ruth Huey, William Lindstrom, Michel F Sanner, Richard K Belew, David S Goodsell, and Arthur J Olson. Autodock4 and autodocktools4: Automated docking with selective receptor flexibility. Journal of computational chemistry, 30(16):2785–2791, 2009.

[51] X. Peng, S. Luo, J. Guan, Q. Xie, J. Peng, and J. Ma. Pocket2Mol: efficient molecular sampling based on 3D protein pockets. Proc. 39th Int. Conf. Mach. Learn. (PMLR 162), 162:17644–17655, 2022.

[52] D. Polykovskiy et al. Molecular sets (MOSES): a benchmarking platform for molecular generation models. Front. Pharmacol., 11:565644, 2020. doi: 10.3389/fphar.2020.565644.

[53] S. Pushpakom et al. Drug repurposing: progress, challenges and recommendations. Nat. Rev. Drug Discov., 18(1):41–58, 2019. doi: 10.1038/nrd.2018.168.

[54] Egor Putin, Arip Asadulaev, Quentin Vanhaelen, Yan Ivanenkov, Alexey Aladinskiy, Polina Mamoshina, Mark Korzinkin, Alexey Moskalev, and Alex Zhavoronkov. Reinforced adversarial neural computer for de novo molecular design. Journal of Chemical Information and Modeling, 58(6):1194–1204, 2018.

[55] RDKit, online. RDKit: Open-source cheminformatics. http://www.rdkit.org, 2013. [Online; accessed 11-April-2013].

[56] P. Renz, D. Van Rompaey, J. K. Wegner, S. Hochreiter, and G. Klambauer. On failure modes in molecule generation and optimization. Drug Discov. Today Technol., 32–33:55–63, 2019.

[57] D. Rogers and M. Hahn. Extended-connectivity fingerprints. J. Chem. Inf. Model., 50(5):742–754, 2010. doi: 10.1021/ci100050t.

[58] L. Ruddigkeit, R. van Deursen, L. C. Blum, and J.-L. Reymond. Enumeration of 166 billion organic small molecules in the chemical universe database GDB-17. J. Chem. Inf. Model., 52(11):2864–2875, 2012. doi: 10.1021/ci300415d.

[59] A. A. Sadybekov et al. Synthon-based ligand discovery in virtual libraries of over 11 billion compounds. Nature, 601(7893):452–459, 2022. doi: 10.1038/s41586-021-04220-9.

[60] K. Sriram and P. A. Insel. G protein-coupled receptors as targets for approved drugs: how many targets and how many drugs? Mol. Pharmacol., 93(4):251–258, 2018. doi: 10.1124/mol.117.111062.

[61] Teague Sterling and John J Irwin. Zinc 15–ligand discovery for everyone. Journal of chemical information and modeling, 55(11):2324–2337, 2015.

[62] D. Stumpfe and J. Bajorath. Exploring activity cliffs in medicinal chemistry. J. Med. Chem., 55(7): 2932–2942, 2012. doi: 10.1021/jm201706b.

[63] Matt Swain. Molvs: molecule validation and standardization. Web Page, 2018.

[64] B. I. Tingle, K. G. Tang, M. Castanon, J. J. Gutierrez, M. Khurelbaatar, C. Dandarchuluun, Y. S. Moroz, and J. J. Irwin. ZINC-22: a free multi-billion-scale database of tangible compounds for ligand discovery. J. Chem. Inf. Model., 63(4):1166–1176, 2023. doi: 10.1021/acs.jcim.2c01253.

[65] Oleg Trott and Arthur J Olson. Autodock vina: improving the speed and accuracy of docking with a new scoring function, efficient optimization, and multithreading. Journal of computational chemistry, 31(2): 455–461, 2010.

[66] W. P. Walters and M. Murcko. Assessing the impact of generative AI on medicinal chemistry. Nat. Biotechnol., 38(2):143–145, 2020. doi: 10.1038/s41587-020-0418-2.

[67] Yanli Wang, Jewen Xiao, Tugba O Suzek, Jian Zhang, Jiyao Wang, and Stephen H Bryant. Pubchem: a public information system for analyzing bioactivities of small molecules. Nucleic acids research, 37(suppl 2): W623–W633, 2009.

[68] David Weininger. Smiles, a chemical language and information system. 1. introduction to methodology and encoding rules. Journal of Chemical Information and Computer Sciences, 28(1):31–36, 1988.

[69] Chi Heem Wong, Kien Wei Siah, and Andrew W Lo. Estimation of clinical trial success rates and related parameters. Biostatistics, 20(2):273–286, 2019. doi: 10.1093/biostatistics/kxx069.

