## Supplementary Information for "Interpretable lead optimisation by deterministic bidirectional traversal of the space between known actives"

### A Supplementary Figures

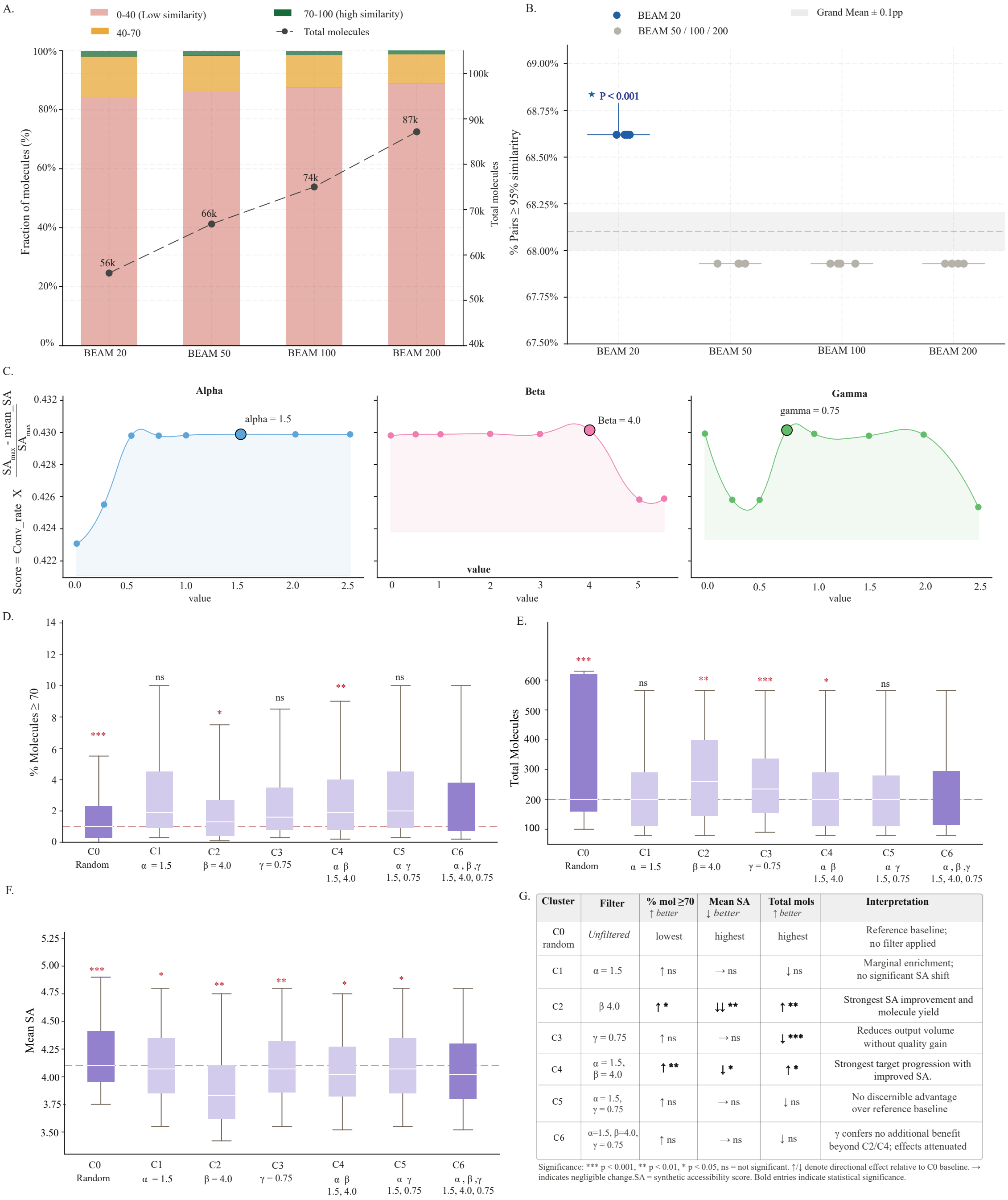



G.

| Cluster | Filter | % mol ≥70<br>↑ *better* | Mean SA<br>↓ *better* | Total mols<br>↑ *better* | Interpretation |
| --- | --- | --- | --- | --- | --- |
| C0 random | *Unfiltered* | lowest | highest | highest | Reference baseline; no filter applied |
| C1 | $\alpha = 1.5$ | ↑ ns | → ns | ↓ ns | Marginal enrichment; no significant SA shift |
| C2 | $\beta$ 4.0 | ↑ * | ↓↓ ** | ↑ ** | Strongest SA improvement and molecule yield |
| C3 | $\gamma = 0.75$ | ↑ ns | → ns | ↓ *** | Reduces output volume without quality gain |
| C4 | $\alpha = 1.5$, $\beta = 4.0$ | ↑ ** | ↓ * | ↑ * | Strongest target progression with improved SA. |
| C5 | $\alpha = 1.5$, $\gamma = 0.75$ | ↑ ns | → ns | ↓ ns | No discernible advantage over reference baseline |
| C6 | $\alpha=1.5$, $\beta=4.0$, $\gamma = 0.75$ | ↑ ns | → ns | ↓ ns | $\gamma$ confers no additional benefit beyond C2/C4; effects attenuated |

Significance: *** $p < 0.001$, ** $p < 0.01$, * $p < 0.05$, ns = not significant. ↑/↓ denote directional effect relative to C0 baseline. → indicates negligible change.SA = synthetic accessibility score. Bold entries indicate statistical significance.

Figure S1: **Two-step optimisation of beam size and scoring parameters, followed by ablation of scoring components on molecular generation quality. A–B.** Beam size selection, evaluated on the beam-search phase alone, before deterministic reconstruction (300 drug pairs). BEAM 20 yielded the highest fraction of pairs with $\geq 95\%$ mutual similarity ($p < 0.001$) and was selected for subsequent analyses. **C.** Hyperparameter optimisation during algorithm development. Candidate weighting coefficients ($\alpha$, $\beta$, and $\gamma$) were initially evaluated using a composite objective balancing conversion rate and synthetic accessibility. Subsequent ablation showed that $\gamma$ did not improve molecular quality or recovery and was therefore excluded from the final scoring function. **D–F.** Ablation study (858 unseen molecular pairs) evaluating percentage of molecules with $\geq 70\%$ similarity to the target ($\uparrow$ better), mean synthetic accessibility (SA) score ($\downarrow$ better), and total molecule yield ($\uparrow$ better). **G.** $\beta$ alone (C2) maximised synthetic accessibility improvement and molecule yield, whereas the combined $\alpha + \beta$ configuration (C4) achieved the strongest improvement in target progression while simultaneously improving synthetic accessibility. Inclusion of $\gamma$ conferred no additional benefit.

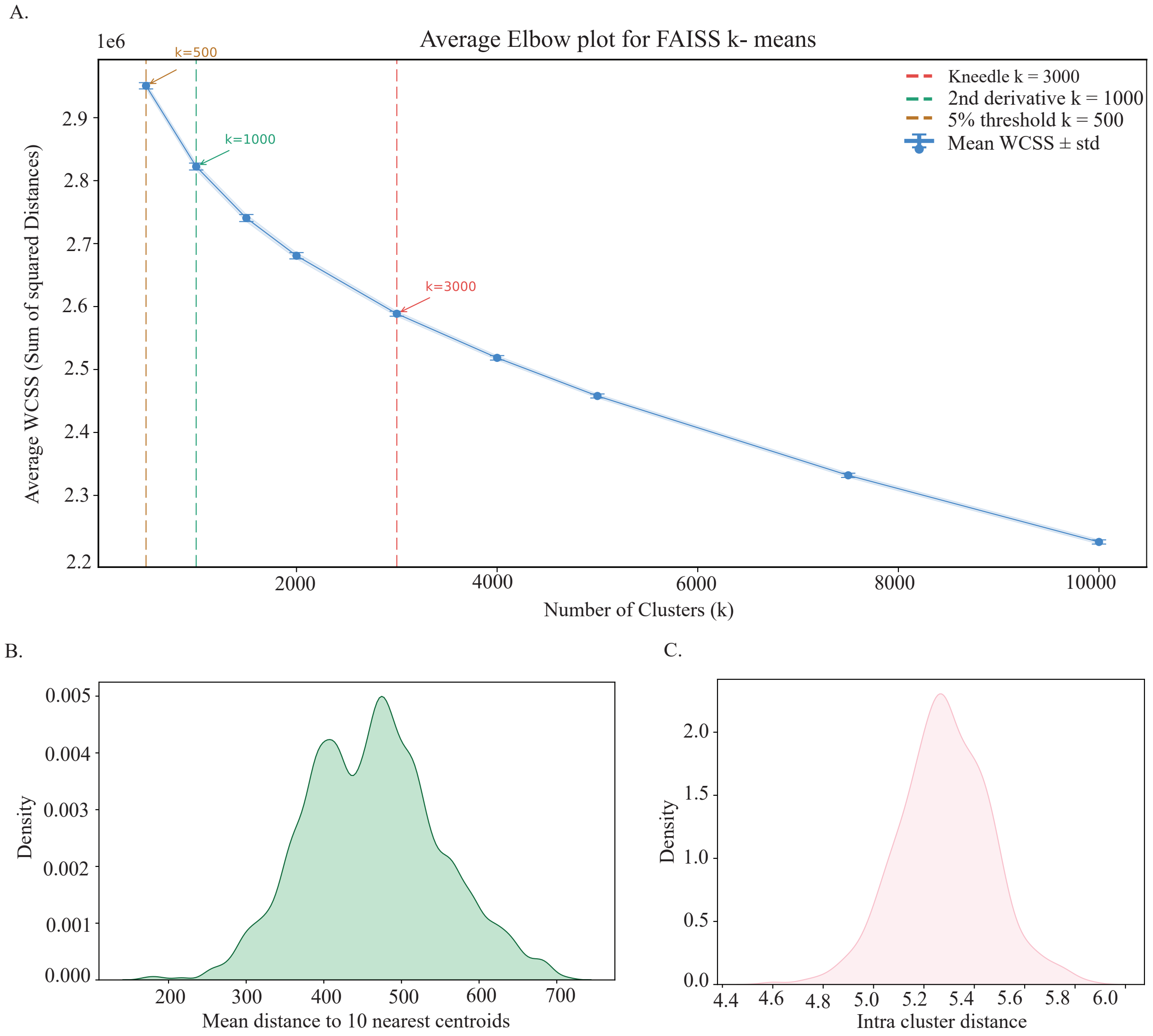



Figure S2: **Determination of the optimal number of clusters ($k$) for FAISS-based k-means clustering of molecular fingerprints.** **A.** Average elbow plot showing the within-cluster sum of squared distances (WCSS) across 10 independent clustering runs, each performed on 200,000 randomly sampled molecules represented using 2048-bit Morgan fingerprints. Error bars denote standard deviation across runs. Three independent elbow-detection strategies were evaluated: Kneedle method ($k = 3000$), second-derivative analysis ($k = 1000$), and a 5% percentage-drop threshold ($k = 500$). Although the Kneedle method suggested a larger cluster count, $k = 1000$ was selected for downstream analysis as it provided a favorable balance between clustering granularity, stability, and computational feasibility for large-scale screening. Beyond $k = 1000$, the reduction in WCSS became progressively marginal relative to the substantial increase in computational cost and memory requirements. **B.** Distribution of mean distances to the 10 nearest cluster centroids, illustrating compact and well-separated cluster organization. **C.** Distribution of intra-cluster distances, indicating overall cluster cohesion across the selected clustering configuration.

| Intermediate | DrugCentral molecule | DrugCentral ID | Tanimoto | Input molecule 1 | Input molecule 2 |
| --- | --- | --- | --- | --- | --- |
| `COC1=CC=CC=C1O` | guaiacol_FDA | 1334 | 1.00 | `Oc4c3OC7c2c(c1ccccc1n2)CC6(O)C5N(CCC67c3c(cc4)C5)CC8CC8` | `CCN(CC)C(c1ccc(cc1)C(c2cccc(c2)O)N3C(CN(C(C3)C)Cc4ccccc4C)=O` |
| `C[C@H](N)CC1=CC=CC(O)=C1` | gepefrine | 1290 | 1.00 | `Oc4c3OC7c2c(c1ccccc1n2)CC6(O)C5N(CCC67c3c(cc4)C5)CC8CC8` | `CCN(CC)C(c1ccc(cc1)C(c2cccc(c2)O)N3C(CN(C(C3)C)Cc4ccccc4C)=O` |

Table 1: The provenance table for the two tested compounds, Guaiacol and Gepefrine along with their DrugCentral ID similarity with intermediate molecule.

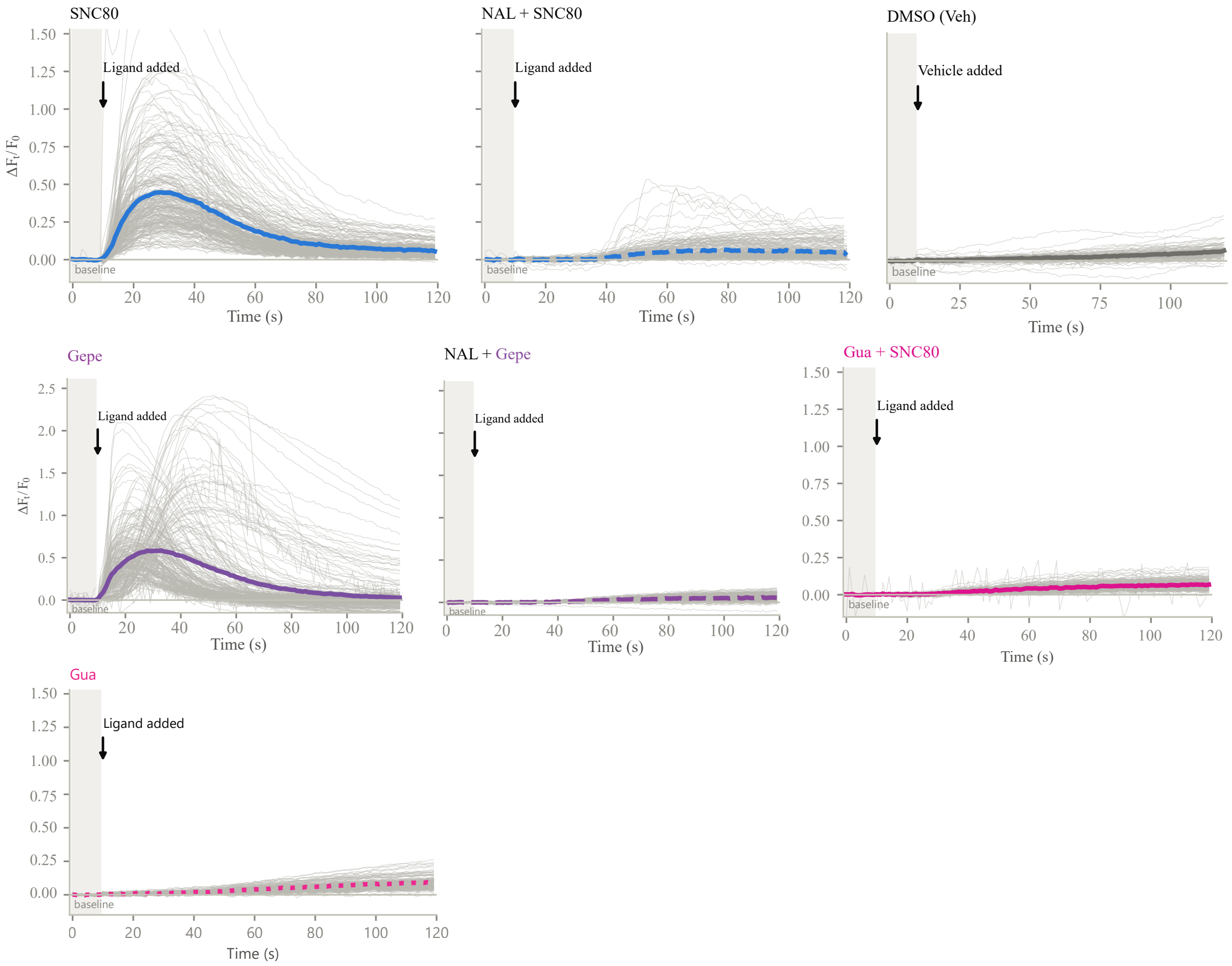



Figure S3: Individual-cell calcium response traces following treatment with SNC80, Gepefrine and Guaiacol. Grey traces represent fluorescence responses ($\Delta F_t/F_0$) of individual cells, while coloured solid or dashed lines indicate the corresponding mean responses. The shaded region indicates the baseline recording period, and arrows mark ligand or vehicle addition. Gepefrine elicited calcium responses comparable to those observed with SNC80, whereas naloxone pre-treatment markedly reduced both responses. Guaiacol pre-treatment suppressed the SNC80-induced calcium response, while Guaiacol alone did not produce a substantial transient calcium response. DMSO served as the vehicle control.

| Drug | Approval Status | Authority | Comments |
| --- | --- | --- | --- |
| Aceclidine | Not specified | — | Cholinergic agent |
| Alprenolol | Not specified | — | Beta-adrenergic blocker |
| Amfetamine | Not specified | — | Central nervous system stimulant |
| Bunitrolol | Not specified | — | Beta-adrenergic blocker |
| Dexamfetamine | Not specified | — | CNS stimulant |
| Dopamine | Approved | FDA | Cardiovascular agent |
| Epinephrine | Approved | FDA worldwide | Essential medicine |
| Etilamfetamine | Not specified | — | Sympathomimetic stimulant |
| Gepefrine | Approved (regional) | Some countries | Sympathomimetic |
| Guaiacol | Approved | FDA | Expectorant |
| Levamfetamine | Not specified | — | CNS stimulant; stereoisomer of amphetamine |
| Levmetamfetamine | Not specified | — | Nasal decongestant; sympathomimetic |
| Mepindolol | Not specified | — | Beta-adrenergic blocker |
| Methamphetamine | Approved (controlled) | FDA | CNS stimulant with restricted medical use |
| Monoctanoin | Not specified | — | Medium-chain triglyceride; used in bile duct stone dissolution |
| Norepinephrine | Approved | FDA | Vasopressor agent |
| Octopamine | Not approved | — | Research / supplement compound |
| Oxedrine | Not specified | — | Sympathomimetic agent |
| Phenpromethamine | Not specified | — | Sympathomimetic stimulant |
| Pindolol | Approved | FDA | Beta-adrenergic blocker |
| Racepinefrine | Approved | FDA | Sympathomimetic bronchodilator |
| Scopolamine | Approved | FDA | Anticholinergic agent |
| Tyramine | Not approved | — | Biogenic amine; research compound |
| Tuaminoheptane | Not specified | — | Sympathomimetic nasal decongestant |
| Propofol | Approved | FDA | Intravenous anesthetic |

Table 2: Approval status annotation of DrugCentral compounds recovered from the GPCR-derived intermediates.

| Drug | Approval Status | Authority | Comments |
| --- | --- | --- | --- |
| 4-Dimethylaminophenol | Not approved | — | Experimental compound; methemoglobin-forming agent |
| Acetanilide | Withdrawn / Historical | — | Former analgesic and antipyretic |
| Amfetamine | Not specified | — | Central nervous system stimulant |
| Betamipron | Approved | Japan | Renal protective agent used with panipenem |
| Biphenylol | Not specified | — | Phenolic compound |
| Buramate | Not specified | — | Pharmacological information not specified |
| Dexamfetamine | Not specified | — | CNS stimulant |
| Hydroquinone | Approved (regional) | Some countries | Skin-lightening agent |
| Hydroxyamfetamine | Approved | FDA | Sympathomimetic; ophthalmic diagnostic agent |
| Levamfetamine | Not specified | — | CNS stimulant; stereoisomer of amphetamine |
| Levmetamfetamine | Not specified | — | Nasal decongestant; sympathomimetic |
| Mequinol | Approved (regional) | Some countries | Depigmenting agent |
| Methamphetamine | Approved (controlled) | FDA | CNS stimulant with restricted medical use |
| Paracetamol | Approved | FDA worldwide | Analgesic and antipyretic |
| Paroxypropione | Not specified | — | Phenolic compound |
| Phenacetin | Withdrawn | FDA withdrawn | Analgesic removed due to safety concerns |
| Phenelzine | Approved | FDA | MAO inhibitor antidepressant |
| Pheniprazine | Not approved / Historical | — | MAO inhibitor; antidepressant |
| Pholedrine | Not specified | — | Sympathomimetic agent |
| Resorcinol | Approved (regional) | Some countries | Topical antiseptic and dermatological agent |
| Salicylamide | Approved (regional) | Some countries | Analgesic and antipyretic |
| Tyramine | Not approved | — | Biogenic amine; research compound |
| Tyrosine | Not applicable as a drug | — | Amino acid; nutritional compound |
| Doconexent | Not specified | — | Omega-3 fatty acid (DHA) |

Table 3: Approval status annotation of DrugCentral compounds recovered from the PPAR$\gamma$-derived intermediates.
